# Serglycin’s role in Sorafenib Resistance and Is Counteracted by Yin Yang Gong Ji *via* the SRGN/TGFβ2 Axis in Primary Liver Cancer

**DOI:** 10.64898/2026.11.29.769400

**Authors:** Xiaoxiao Wang, Haixia Sun, Jinmei Luo, Yongwei Li

**Affiliations:** Department of Traditional Chinese Medicine, The Third Affiliated Hospital of Sun Yat-sen University, Guangzhou, Guangdong, China; Department of Infectious Diseases, The Third Affiliated Hospital, Sun Yat-Sen University, Guangzhou, 510630, China; Department of Geriatrics, The Third Affiliated Hospital, Sun Yat-Sen University, Guangzhou, 510630, China

**Keywords:** Primary liver cancer (PLC), Sorafenib, Serglycin (SRGN), TGFβ2, Exosomes, Yin Yang Gong Ji (YYGJ), Magnoline

## Abstract

**Background:** Serglycin (SRGN) is an intracellular and extracellular proteoglycan, promoting tumor progression and broad-spectrum chemoresistance. Its role in sorafenib resistance remains unclear, and specific SRGN inhibitors are not available.

**Methods:** SRGN expression was correlated with sorafenib response in patients from the phase 3 STORM trial (GSE109211) and in HCC cell lines from GDSC2, complemented by transcriptomic and weighted gene co-expression network analyses. Acquired sorafenib-resistant cells (HepG2R/Huh7R) and SRGN-overexpressing HepG2 cells were treated with a formula of traditional Chinese medicine Yin Yang Gong Ji (YYGJ), sorafenib, or their combination. Resistance phenotypes, SRGN/TGFβ2 signaling, and exosomes secretion and cargo were evaluated *in vitro*, and Huh7R xenografts were assessed *in vivo*. YYGJ-containing serum was examined by UPLC-Q-TOF-MS, followed by molecular docking and 100-ns molecular dynamics (MD) simulations for targeting SRGN/TGFβ2 signaling.

**Results:** High SRGN expression was significantly associated with sorafenib resistance (odds ratio 5.40 per log₂ unit, 95% CI 2.78–10.51; resistance rate 87.9% vs. 50.0% in SRGN-high vs. SRGN-low HCC group, P = 0.0013) and with higher sorafenib area under the dose–response curve *in vitro*. The treatment-by-SRGN interaction had no difference between sorafenib group and placebo group. A persistent acquired resistance was established and accompanied by induction of SRGN/TGFβ2 axis and residual pathway responsiveness with decreased p-PI3K and p-Smad2 and increased p-p38 MAPK. Resistance phenotypes were attenuated by YYGJ. The SRGN/TGFβ2 feedback loop was suppressed by reducing SRGN and TGFβ2 secretion. In SRGN-overexpressing HepG2 cells, exosome biogenesis and exosomal SRGN, TGFβ2, and P-gp were suppressed by YYGJ, and exosome-mediated transfer of resistance was suppressed in HepG2R/Huh7R. In *vivo*, YYGJ synergized with sorafenib against resistant xenografts without hepatotoxicity or nephrotoxicity. Among 30 constituents of YYGJ, a bisbenzylisoquinoline alkaloid magnoline exhibited the robust binding affinity to SRGN. Dependent on sulfation and glycosylation, the binding sites were primarily LEU-70 and ARG-71.

**Conclusions:** We provide the first clinical evidence that high SRGN predicted sorafenib resistance in HCC. An SRGN/TGFβ2 feedback loop sustained acquired resistance and spread via exosomes. This loop was suppressed by YYGJ of which magnoline is a novel potential drug candidate for targeting SRGN. It is previously unreported the dynamic evidence that sulfation- and glycosylation-dependent conformational changes shift the binding sites toward the N-terminal domain of SRGN.

---

Primary liver cancer (PLC) ranks the sixth most common cancer and the third leading cause of cancer-related death in the world (Sung et al., 2026). Hepatocellular carcinoma (HCC) represents the most predominant pathological type of PLC, arising on the background of liver cirrhosis and chronic hepatitis induced by hepatitis B virus infection, aflatoxin exposure, alcohol consumption, and metabolic disorders, etc (Wang et al., 2026). Targeted therapy, *e.g.*, sorafenib, lenvatinib, regorafenib, cabozantinib and ramucirumab, and immunotherapy are important for advanced HCC. However, HCC shows limited sensitivity to sorafenib, with a RECIST partial-response rate of only 2%–3.3%; and sorafenib prolonged median overall survival (OS) versus placebo by 2.3–2.8 months (Llovet et al., 2008, Cheng et al., 2009). Drug resistance is a prominent hallmark of PLC. Multiple mechanisms of primary and acquired resistance to sorafenib have been investigated. Apoptosis dysregulation, drug efflux pumps including ABCG2 (ATP-binding cassette sub-family G member 2)/BCRP, ABCC1/multidrug resistance-associated protein 1(MRP1) and ABCB1/ P-glycoprotein (P-gp), CD44, the oncogenic pathways TGFβ, MYC, PI3K/AKT, etc., play important roles in HCC resistance (Ladd et al., 2024). As the first-line treatment, sorafenib-based combination therapy with other antitumor agents has become a major focus in HCC.

Serglycin (SRGN, UniProt: P10124), an important ligand of CD44, is an intracellular and extrocellular proteoglycan. It plays a broad oncogenic role in breast cancer, HCC, nasopharyngeal carcinoma, etc., and drives chemoresistance, epithelial–mesenchymal transition (EMT), cancer stemness, and angiogenesis (Athanasopoulos et al., 2026, Manou et al., 2020, He et al., 2014, Tanaka et al., 2018, Lian et al., 2025). SRGN has been implicated in resistance to a broad spectrum of structurally and mechanistically distinct chemotherapeutics, including doxorubicin, methotrexate, cisplatin, and vincristine (Beyer-Sehlmeyer et al., 1999), 5-fluorouracil and paclitaxel (Zhang et al., 2020). The mechanisms of drug resistance involve non-classical programs, such as putative intracellular drug sequestration by glycosaminoglycan chains (Beyer-Sehlmeyer et al., 1999), and classical mechanisms, *e.g.,* miR-26b-5p-mediated regulation of SRGN which modulates the drug efflux pumps BCRP and MDR1(Du et al., 2022). Although SRGN has been implicated in HCC progression and sorafenib-based combination therapy (Lian et al., 2025, Zhang et al., 2025), its role in sorafenib resistance has not been systematically investigated. Whether SRGN causally drives drug resistance, and the molecular basis of its broad-spectrum activity, remain to be elucidated.

Transforming growth factor-β (TGFβ) signaling is one of hallmark pathways upregulated in SRGN-elevated tumor cells; high-SRGN tumor cells consistently display marked activation of the TGFβ signaling in HCC and GBM (Zhang et al., 2025, Manou et al., 2024). It sustains TGFβ receptor I–dependent tumorigenic signaling and, via a CD44/CREB1-dependent mechanism, promotes TGFβ2 secretion and EMT, whereas TGFβ2 in turn activates Smad2/Smad3 to transcriptionally upregulate SRGN, thereby closing a self-reinforcing SRGN–TGFβ2 autocrine loop that may promote tumor progression (Zhang et al., 2017, Tellez-Gabriel et al., 2022). Rather than inhibiting either node alone, targeting the SRGN/TGFβ axis to break the positive feedback loop may represent a promising strategy for more effective tumor suppression.

However, the molecular dynamics of SRGN reveal that P10124 exhibits marked conformational flexibility, with substantially elevated Root Mean Square Deviation (RMSD) and radius of gyration (Rg) values, implying a lack of stable, druggable binding pockets. Variable glycosylation and broad physiological distribution, expression in normal hematopoietic cells, endothelial cells, and mast cells, render it poorly suited for conventional small-molecule inhibition (Athanasopoulos et al., 2026, Rönnberg and Pejler, 2012, Ma et al., 2020). Since its cloning 40 years ago, no specific inhibitors or neutralizing antibodies are currently available for SRGN. We investigated the role of SRGN in sorafenib resistance, and sought to screen natural products to counteract the SRGN/TGFβ2 positive feedback loop pathway.

Nationwide, nearly half of patients (49.07%) with chronic diseases receive traditional Chinese medicine (TCM) therapies (Cao et al., 2025). TCM has been widely applied and plays an important role in the treatment of PLC (Chen et al., 2020). Combination with artesunate, or quercetin may reverse acquired sorafenib-resistance (Jing et al., 2019, Zhang et al., 2024). Whether TCM formulae affect sorafenib resistance, as TCM monomers do, warrants further investigation. Yin Yang Gong Ji (YYGJ) pill was a famous TCM prescription recorded in Yizong Bidu (Essential Readings in Medicine) which is written by Li Zhongzi in Ming Dynasty. The prior study showed YYGJ inhibited proliferation and invasion, and promoted apoptosis in PLC cell lines (Li et al., 2020). In the present study, GSE109211 cohort was enrolled to investigate the role of SRGN in sorafenib resistance. Two acquired sorafenib-resistant PLC cell lines and SRGN-overexpressing HepG2SG were constructed. A persistent acquired resistance was accompanied by residual pathway responsiveness (PARRPR) to sorafenib. YYGJ attenuated phenotypes of sorafenib resistance and modulated SRGN/TGFβ2 axis *in vitro* and *in vivo*. Magnoline (pubChemID 362563), a constituent of YYGJ, showed excellent binding affinity with SRGN.

## 2. Materials and methods

### 2.1 Patients

The primary cohort was GSE109211, derived from the biomarker companion study of STORM, a phase III randomized controlled trial of sorafenib as adjuvant therapy for HCC(Pinyol et al., 2018, Pinyol et al., 2019). Samples were formalin-fixed, paraffin-embedded tumor tissues obtained after surgical resection, and profiled on the Illumina HumanHT-12 WG-DASL V4.0 R2 expression array (GPL13938), comprising 140 cases (67 in sorafenib group, 73 in placebo group). Raw data were normalized using the cubic spline algorithm. Resistance and sensitivity were defined according to the original trial’s efficacy stratification: patients with recurrence-free survival (RFS) benefit were classified as sensitive, the others as resistant. In sorafenib arm, there were 46 resistant and 21 sensitive cases. All subsequent analyses were restricted to the sorafenib-treated population, within which the median SRGN expression was used as the cutoff to define high- (n=33) and low-expression (n=34) groups.

### 2.2 Gene profile Analysis

Expression values were log2-transformed. Probes were mapped to unique gene symbols; ambiguous probes matching multiple genes were removed, values were averaged for genes with multiple probes. The Wilcoxon rank-sum test is used to assess differential expression between-groups. To determine whether SRGN expression was associated with sorafenib resistance, a logistic regression model including the treatment-by-SRGN interaction term was fitted which was tested via likelihood-ratio test comparing models. Differential expression analysis was performed with limma, using thresholds of |log₂FC| > 1 and false discovery rate (FDR) < 0.05. Over-representation analyses of Gene Ontology and KEGG pathways, as well as gene set enrichment analysis (GSEA) based on genome-wide gene ranking, were all conducted with clusterProfiler, and results were filtered at FDR < 0.05. The KEGG gene sets were restricted to canonical pathways, excluding disease-variant-based extended collections.

### 2.3 Cell lines drug sensitivity

Cell-line drug sensitivity data were taken from GDSC2 (release 8.4) sorafenib dose–response fits, with matching expression profiles from the Cell Model Passports RNA-seq TPM matrix; both were linked via unified model identifiers.

### 2.4 Induction of sorafenib-resistant PLC cell Lines

HepG2 (ATCC HB-8065), a hepatoblastoma cell line from which C3A is derived, and Huh7 (JCRB0403), a HCC cell line, were cultured in high-glucose DMEM (Cat. No. C11995500BT, Gibco, Waltham, MA, USA) supplemented with 10% FBS (Cat. No. ST30-3302, PAN-Biotech GmbH, Adenbach, Germany) and 1% penicillin–streptomycin at 37 °C in a humidified 5% CO₂ atmosphere. Cells in the logarithmic growth phase were used for experiments. Sorafenib (S7397, Selleck, Houston, TX, USA), dissolved in 0.1% DMSO (S1209, Selleckchem, Houston, TX, USA), was used to induce drug resistance. The gradient dose began at 1 μmol/L. After 2 weeks of culture, the sorafenib concentration was elevated. If a small number of cells survived, they were transferred to a smaller well. The medium containing sorafenib was removed and replaced with fresh DMEM. When cell confluence reached 70%–80%, a higher concentration of sorafenib was added. Until the IC_50_ value of 6.6 μmol/L was finally set as the screening concentration for at least 6 months. The resistant cell lines, designated HepG2R and Huh7R, were maintained in medium containing 1 μmol/L sorafenib. DMSO 0.1% (v/v) was used in the other groups for parallel comparison.

### 2.5 SRGN-overexpressing HepG2SG cell Line

HepG2SG and control HepG2NC were constructed using *SRGN* (NCBI132 ID: 5552) and pLVX-IRES-Neo vector as previously described ^[10]^.

### 2.6 Preparation for YYGJ lyophilized powder

The herbs were purchased from Guangzhou Zhixin Chinese Herbal Pieces Co., Ltd. (Drug Production License No.: Yue 20110108), and their components are listed in Supplementary Table.1. The herbs were soaked, decocted and filtered through gauze. The filtrate was concentrated under reduced pressure at 60 °C, precipitated with 95% ethanol, refrigerated at 4 °C for 24 h, and centrifuged at 4000 rpm for 15 min. The supernatant was further concentrated at 60 °C until alcohol-free to yield a thick paste. The paste was aliquoted into lyophilization vials (thickness ≤ 1 cm), pre-frozen at −80 °C for 6 h, and lyophilized at −40 °C (0.1 mBar, 12 h) to remove free water, followed by secondary drying at 25 °C (0.01 mBar, 6 h) to eliminate bound water. The resulting lyophilized powder was ground, sieved through an 80-mesh sieve, sealed in light-proof glass bottles and stored at −20 °C. A 2 mg/mL stock solution was prepared by dissolving 2 mg of the powder in 1 mL PBS, sonicating at 40 kHz for 10 min, and filtering through a 0.22 μm nylon membrane for subsequent experiments. The groups were compared under identical solvent conditions receiving the same final DMSO concentration and an equal PBS volume.

### 2.7 Preparation for YYGJ-containing serum

Healthy Sprague-Dawley(SD)rats (n=8, male and female each half, weighing 200±10g and 63–70 days) were purchased from the Guangdong Medical Experimental Animal Center (license number SCXK (China,Guangdong) 2013–0002, qualification No. 44007200026853, and feed certification No. 0082700). After adaptive feeding for 3 days, the rats were randomly assigned to blank serum control and YYGJ-containing serum groups using a random number table. Rats were treated with YYGJ lyophilized powder (0.107g diluted in 1mL saline) intragastrically by gavage twice daily for 7 days. Blood was taken from the aorta 2h after the last gavage, the serum was separated and passed through a 0.22 μm filter, aseptically aliquoted and stored at −20°C for later use. The study was approved by Rulge Biotechnology Committee for the Institutional Animal Care and Use (ethical approval number: 20230201002).

### 2.8 Preparation for conditioned medium

Conditioned Medium(CM) were prepared from both Huh7R and HepG2R which were treated with vehicle (DMSO) as control, GW4869 (10μΜ, Cat. No.: HY-19363, Med Chem Express (MCE), Monmouth Junction, NJ, USA), YYGJ lyophilized powder, and combination therapy (GW4869 plus YYGJ). Both were diluted in DMSO. GW4869 was added for 6h, then YYGJ administered for 48 h. The original medium was discarded, cells were washed with PBS, and serum-free medium was supplemented for another 24h incubation. Subsequently, cell supernatants were collected as CM and preserved at −80℃. Huh7 and HepG2 cells were incubated with the CMs for 48 h.

### 2.9 CCK-8 assay

Cell viability was determined by CCK-8 follow the manufacturer’s instructions. After treatment, 10μL CCK-8 (Cat. No.:GK10001, GlpBio Technology Inc., Montclair, USA) solution was added to each well and incubated for 2h. The absorbance at 450 nm was measured using a microplate reader. Inhibition rate = [1−(OD experiment –OD blank) / (OD control –OD blank)]×100%. The half-maximal inhibitory concentration (IC_50_) was calculated. Resistance index (RI) was defined as: Resistance index (RI) = IC_50_(resistant cells) / IC_50_(parental cells). All experiments were performed in triplicate and repeated three times independently.

### 2.10 Transwell assay for invasion and migration

Matrigel (Cat. No.:356234, Corning Incorporated, Corning, NY, USA) was diluted 1:8 with cold serum-free medium and coated on the upper Transwell chamber. After 12h of serum starvation, 3.0×10^3^ cells in 200 μL serum-free medium were added to the upper chamber, and 500 μL DMEM containing 15% FBS was added to the lower chamber. After 24 h incubation, invaded cells were fixed with 4% paraformaldehyde, stained with 0.1% crystal violet, and counted in five random fields using ImageJ. For migration, matrigel were not added. The results were obtained from three independent experiments with three replicates each.

### 2.11 Apoptosis assay by flow cytometric analysis

Cell apoptosis was assayed by the Annexin V-FITC/PI Apoptosis Kit (Cat. No.:E-CK-A211, Elabscience Biotechnology Co., Ltd, Wuhan, China) following the manufacturer’s instructions. After 48 h of treatment, cells were harvested, washed, and gently resuspended in binding buffer and stained with Annexin V-FITC and PI in the dark for 15 min at room temperature, then examined within 1 h. Acquiring 10,000–20,000 events, debris and doublets were excluded based on FSC/SSC and FSC-H gating. In the FITC versus PI dot plot, populations were defined as follows: viable cells (Annexin V⁻/PI⁻), early apoptotic cells (Annexin V⁺/PI⁻), late apoptotic cells (Annexin V⁺/PI⁺), and necrotic cells (Annexin V⁻/PI⁺). Total apoptosis was calculated as the sum of early and late apoptosis. Data were analyzed using FlowJo software. Experiments were performed with n ≥ 3.

### 2.12 Quantitative real time PCR (qRT-PCR)

Total RNA was isolated using TRIzol NC reagent(Cat. No.:GK20010, GlpBio Technology Inc., Montclair, USA) and reversely transcribed into cDNA. qRT-PCR was performed with SYBR Green qPCR Master Mix(Cat. No.:GK10002, GlpBio Technology Inc., Montclair, USA). The relative mRNA expression was analyzed using the 2^^(-△△CT)^ method. Primer sequences are listed in Supplementary Table. 2.

### 2.13 Western blotting (WB)

The Western Blot Detection Kit (Cat. No.:E-IR-R304A, Elabscience Biotechnology Co., Ltd, Wuhan, China) was applied for the detection of proteins following the manufacturer’s instructions. Cells were harvested and washed with ice-cold PBS. Total protein was extracted using radioimmunoprecipitation assay (RIPA) lysis buffer supplemented with protease and phosphatase inhibitors, followed by incubation on ice for 30 min and centrifugation at 12,000×g for 15 min at 4℃ to obtain the supernatant. Protein concentration was quantified using a bicinchoninic acid (BCA) protein assay kit. Protein samples were mixed with 5× SDS loading buffer and denatured at 95℃for 10 min. Equal amounts of protein were separated by 8%-10% SDS-polyacrylamide gel electrophoresis (SDS-PAGE) and transferred onto polyvinylidene difluoride (PVDF) membranes. The membranes were blocked with 5% non-fat dry milk in TBST for 4 h at room temperature, then incubated overnight at 4℃ with primary antibodies(anti-GAPDH: 1:10,000, Kangcheng, Shanghai, China, KC-5G5; Phospho-p38 MAPK (Thr180/Tyr182) (3D7) Rabbit mAb: 1:1000, CST, #9215; Phospho-PI3K p85 alpha (Tyr607) Antibody affinity: 1:1000, AF3241; Phospho-Smad2: 1:1000, CST3108). After washing three times with TBST, the membranes were incubated with HRP-conjugated secondary antibodies (Rabbit Anti-Mouse IgG (H+L): 1:400, southern biotech, 6170-05; Goat Anti-Rabbit IgG (H+L chain specific):1:5000, southern biotech, 4050-05) for 1h at room temperature. Immunoreactive bands were visualized using enhanced chemiluminescence (ECL) reagent, and band intensities were quantified with ImageJ software, using GAPDH as the loading control.

### 2.14 Exosomes(EVs) secretion in SRGN-overexpressing HepG2

#### 2.14.1 Exosomes isolation and TEM examination

Both HepG2SG and HepG2NC cells, cultured in EVs-depleted DMEM, were treated with blank serum and YYGJ-containing serum derived from rat described before. Supernatants were collected 48h post-treatment. Exosomes were isolated by ultracentrifugation coupled with ultrafiltration. Cell supernatants were centrifuged, filtered through a 0.22 μm filter, and ultracentrifuged at 110, 000×g for 70 min at 4℃. The pellet was resuspended in PBS, concentrated with a 100 kDa ultrafiltration device, and stored at −80 ℃. For morphological observation, exosomes were negatively stained with 2% uranyl acetate and examined under a transmission electron microscope (TEM).

#### 2.14.2 Nanoparticle tracking analysis (NTA)

Exosome size and concentration were measured with a NanoSight NS500 (Malvern Instruments, UK) using a 405 nm laser and NTA 3.2 software. The instrument was calibrated with 50/200 nm polystyrene beads and primed with PBS (pH 7.4) at 25°C. Purified exosomes were diluted in PBS to an optimal concentration for nanoparticle tracking analysis (NTA), and five 60-s videos were recorded for each sample.

#### 2.14.3 Exosomes proteins assay by WB

The procedures were performed as 2.13 described.

### 2.15 ELISA assay

Human serglycin (SRGN) and TGFβ2 concentrations in cell culture supernatants were measured using commercial ELISA kits (SRGN: Cat. No. LV11498M, Animalunion Biotechnology, Shanghai, China; TGFβ2: Cat. No. EK0981, Boster Biological Technology, Wuhan, China) according to the manufacturer’s instructions. Briefly, 100 μL of supernatant was added to each well and incubated at 37 °C (50 min for SRGN; 90 min for TGFβ2), followed by aspiration and addition of 100 μL biotinylated detection antibody (1:100 dilution) for incubation at 37 °C (50 min for SRGN; 60 min for TGFβ2). After three washes (300 μL per well, 1–2 min each) with blotting dry, 100 μL enzyme conjugate working solution was added and incubated at 37 °C for 30 min, followed by three additional washes. TMB substrate (100 μL for SRGN; 90 μL for TGFβ2) was then added, and the plate was developed in the dark at 37 °C for 20 min. The reaction was terminated with 50–100 μL stop solution, and absorbance at 450 nm was immediately measured using a microplate reader.

### 2.16 Alanine aminotransferase (ALT) activity

ALT activities in serum and cell culture supernatants were measured using an Alanine Aminotransferase (ALT) Activity Fluorometric Assay Kit (Cat. No. E-BC-F038, Elabscience Biotechnology, Wuhan, China) according to the manufacturer’s instructions. Briefly, freshly prepared working solution was added to each sample in a 96-well plate and incubated at the indicated temperature, and ALT levels (IU/L) were calculated based on absorbance at 510 nm using a microplate reader.

### 2.17 Succinate dehydrogenase (SDH) activity

SDH activity was measured using an SDH Activity Assay Kit (Cat. No. E-BC-K649-M, Elabscience Biotechnology, Wuhan, China) according to the manufacturer’s instructions. Logarithmically growing cells were lysed in kit buffer containing the supplied inhibitor by sonication on ice, and mitochondria were isolated by differential centrifugation. The mitochondrial supernatant was collected, and total protein concentration was determined by the BCA assay. For the reaction, 20 μL of sample or blank buffer was mixed with 190 μL of freshly prepared working solution in a 96-well plate; absorbance at 600 nm was recorded immediately (A1) and again after 3 min of incubation in the dark at room temperature (A2). SDH activity (U/g prot) was calculated from the absorbance change (A1 − A2) normalized to total protein content.

### 2.18 Serum creatinine (Scr) assay

Serum creatinine concentrations were measured using a creatinine assay kit (Cat. No. C011-2-1, Nanjing Jiancheng Bioengineering Institute, Nanjing, China). Serum samples were kept on ice and in dark until use. Briefly, 6 μL of serum or standard was added to each well of a 96-well plate, followed by 180 μL of Reagent 1. After incubation at 37 °C, absorbance was recorded at 546 nm (A1). Reagent 2 (60 μL) was then added, and the plate was incubated at 37 °C again before a second reading (A2). Creatinine concentrations were calculated from the absorbance difference (A2 − A1).

### 2.19 Animals and ethics

Male BALB/c nude mice (4–5 weeks old, body weight 18–20 g) were obtained from the Laboratory Animal Center of Guangzhou University of Chinese Medicine [License No. SCXK(Yue)2018-0034]. Animals were housed in a specific pathogen-free (SPF): temperature 22 ± 2 °C, relative humidity 50 ± 10%, and a 12-h light/dark cycle, with free access to sterilized feed and autoclaved drinking water. After a 1-week acclimatization period, tumor inoculation was performed. All animal procedures were approved by the [Institutional Animal Care and Use Committee / Ethics] (ethical approval number: 20230201002) and conducted in accordance with the ARRIVE 2.0 guidelines [1].

### 2.20 Subcutaneous xenograft model

Huh-7 and Huh-7R cells at logarithmic growth phase were harvested by trypsinization, washed three times with serum-free DMEM (10 mL each, 300 × g, 3 min), and resuspended in serum-free DMEM at a density of 5 × 10⁷ cells/mL. Each mouse received a subcutaneous injection of 0.1 mL of the cell suspension into the right axillary region. For the injection, the operator lifted the skin to create a small skin fold, and a 1-mL syringe with a 25-gauge needle was inserted at an angle of approximately 15–30° into the subcutaneous space. The cell suspension was slowly injected, and the needle was gently withdrawn; slight pressure was applied at the puncture site for a few seconds to prevent leakage. Mice were randomly assigned to 5 experimental groups (n = 5 per group) using a stratified randomization method based on body weight.

### 2.21 Reagent preparation

Sorafenib was dissolved in 3.846ml DMSO, added the solvents in turn, ensuring the solution is clear at each step, vortexing, ultrasonication, or water bath heating could be used to assist dissolution. The drugs were diluted at the ratio of 1:10 with PBS (Supplementary Table. 3). Mice were given by oral gavage once a day for 3 weeks or euthanized upon reaching humane endpoints.

### 2.22 Tumor evaluation and experimental endpoints

Body weight and general health status were monitored concurrently. From day 7 post-inoculation, tumor dimensions were measured twice weekly using a digital caliper, recording the longest diameter (L) and the perpendicular shortest diameter (W). Tumor volume (mm³) was calculated using the formula: V = ½ × L × W². On day 28 after inoculation, all mice were euthanized by CO₂ inhalation followed by cervical dislocation to confirm death. Tumors were excised, weighed, and photographed. Humane endpoints were defined as a tumor volume exceeding 2000 mm³ or a longest diameter exceeding 20 mm; any animal reaching these endpoints prematurely was euthanized immediately and the event was documented.

### 2.23 Terminal retro-orbital blood collection and sample processing

At the experimental endpoint, mice were deeply anesthetized with CO_2_ inhalation. Terminal blood was collected from the retro-orbital venous sinus. Approximately 0.5–1.0 mL was obtained. Blood samples were then centrifuged at 3,000 rpm for 10 min, and the supernatant was collected and stored at –80°C for subsequent analysis of ALT, SDH and Scr. Sample preparation, liquid chromatography conditions and mass spectrum conditions were carried out as PANOMIX’s (Nuomi Testing Technology Co., Ltd, Suzhou, China.) instruction as follows. Immediately following collection, mice were euthanized by cervical dislocation in accordance with the IACUC-approved protocol, with no recovery attempted.

### 2.24 Haematoxylin-eosin (H&E) staining

Tumor tissues fixed in 4% paraformaldehyde were dehydrated through a graded ethanol series, cleared in xylene, and embedded in paraffin using standard procedures. The embedded blocks were sectioned at 4 μm thickness on a microtome, and the sections were floated on a 40 °C water bath, mounted onto glass slides, and dried in a 60 °C oven. For histopathological examination, paraffin sections were deparaffinized in xylene, rehydrated through graded ethanol (100% to 70%), and stained with Harris hematoxylin for 3–8 min. After differentiation in 1% acid alcohol and bluing in 0.6% ammonia water, sections were counterstained with eosin for 1–3 min.

### 2.25 Sample preparation for metabolomics testing

These herbal components were tested following as manufacturer’s introduction (PANOMIX). Thaw the experimental sample at 4℃, then vortex the sample for 1 min, and mix and transfer into a 2 mL centrifuge tube; Added 300 µL of 2-chloro-l-phenylalanine (4 ppm, Aladdin, Shanghai, China) solution prepared with 80% methanol water (LC-MS grade methanol (MeOH) from Fisher Scientific (Loughborough, UK).; Ultrapure water from Millipore(Bedford, USA).and vortex for 1 min; Centrifuge for 10 min at 12,000 rpm and 4 °C, filter the supernatant by 0.22 μm membrane and transfer into the detection bottle for LC-MS detection(Demurtas et al., 2021).

### 2.26 Liquid chromatography conditions

The LC analysis was performed on a Vanquish UHPLC System (Thermo Fisher Scientific, USA). Chromatography was carried out with an ACQUITY UPLC ® HSS T3 (2.1 × 100 mm, 1.8 µm) (Waters, Milford, MA, USA). The column maintained at 40 ℃. The flow rate and injection volume were set at 0.3 mL/min and 5 μL, respectively. For LC-ESI (+)-MS analysis, the mobile phases consisted of (B2) 0.1% formic acid in acetonitrile (v/v) and (A2) 0.1% formic acid in water (v/v). Separation was conducted under the following gradient: 0∼1 min, 8% B2; 1∼8 min, 8%∼98% B2; 8∼10 min, 98% B2; 10∼10.1 min, 98%∼8% B2; 10.1∼12 min, 8% B2. For LC-ESI (-)-MS analysis, the analytes was carried out with (B3) acetonitrile and (A3) ammonium formate (5mM). Separation was conducted under the following gradient: 0∼1 min, 8% B3; 1∼8 min, 8%∼98% B3; 8∼10 min, 98% B3; 10∼10.1 min, 98%∼8% B3; 10.1∼12 min, 8% B3(Zelena et al., 2009).

### 2.27 Mass spectrum conditions

Mass spectrometric detection of metabolites was performed on Orbitrap Exploris 120 (Thermo Fisher Scientific, USA) with ESI ion source. Simultaneous MS1 and MS/MS (Full MS-ddMS2 mode, data-dependent MS/MS) acquisition was used. The parameters were as follows: sheath gas pressure, 40 arb; aux gas flow, 10 arb; spray voltage, 3.50 kV and -2.50 kV for ESI (+) and ESI(-), respectively; capillary temperature, 325 ℃; MS1 range, m/z 100-1000; MS1 resolving power, 60000 FWHM; number of data-dependent scans per cycle, 4; MS/MS resolving power, 15000 FWHM; normalized collision energy, 30%; dynamic exclusion time, automatic(Want et al., 2013).

### 2.28 Data processing

UPLC-MS/MS-based profiling was conducted, and metabolites were annotated by matching spectral and accurate-mass data against public databases (e.g., HMDB, KEGG, BioDeepDB, mzVault, MoNA, Metlin., etc.) and an in-house TCM compound library, with confidence levels assigned following MSI criteria.

### 2.29 Drug-likeness evaluation and molecular docking

Drug-likeness (DL) was evaluated by integrating TCMSP-based DL index ≥ 0.18 with Swiss ADME-based predictions of physicochemical properties, GI absorption, and Lipinski/Ghose/ Veber/ Egan/Muegge rules.

The 30 compounds were docked into the described targets (SRGN, TGFβ2, Bcl-2, BAX, ABCG2, PI3K, p38MAPK and Smad2) using the CB-Dock2 web server(Liu et al., 2022), which employs AutoDock Vina as the docking engine. The 3D protein structures were downloaded from the AlphaFold repository (https://alphafold.ebi.ac.uk/) or RCSB PDB: Homepage. The chemical structures of the compounds were obtained from the PubChem database. The binding conformations generated by CB-Dock2 were selected for further analysis, and the molecular interactions were rendered and analyzed using PyMOL 2.5.4.

### 2.30 Molecule dynamics(MD) simulation

For screening the constituents of YYGJ targeting to SRGN, MD simulations were performed using GROMACS 2026.01. The protein–ligand complex was parameterized with the CHARMM36 force field and placed in a cubic periodic box with a minimum distance of 10 Å between the protein and the box boundary. The system was solvated using the TIP3P water model. Steepest-descent energy minimization was carried out until the maximum force was less than 10 kJ·mol⁻¹·nm⁻¹. The system was equilibrated in two steps: (i) an NVT ensemble simulation (100 ps, 310 K) using the V-rescale thermostat, and (ii) an NPT ensemble simulation (100 ps, 1 bar) using the Berendsen barostat. Subsequently, a 100 ns production run was conducted in the NPT ensemble, with temperature coupling maintained using the V-rescale thermostat and pressure coupling switched to the Parrinello–Rahman barostat. A time step of 2 fs was applied, and all bonds were constrained using the LINCS algorithm. Frames were saved every 10 ps. Post-simulation analysis included correction for periodic boundary artifacts. To assess system stability and binding modes, the backbone RMSD, Root Mean Square Fluctuation (RMSF), Rg, and hydrogen-bond occupancy, Solvent Accessible Surface Area (SASA), Time evolution of secondary structure and Free Energy Landscape (FEL) between the protein and ligand were calculated.

### 2.31. Statistical Analysis

All data are expressed as mean ± standard error. The data between groups were compared using two-way ANOVA with Bonferroni’s post-hoc correction. If the normality assumption was violated, the Mann-Whitney U test was applied instead. A two-sided P < 0.05 was considered statistically significant. All statistical analyses were performed using GraphPad Prism 10.6.0 (GraphPad Software, San Diego, CA, USA) or SPSS 22.0 (IBM Corp. Armonk, NY, USA).

## 3. Results

The cubic spline–normalised data showed comparable global expression distributions between the placebo and sorafenib arms (Figure 1A). PCA revealed no clear separation by treatment arm, whereas samples showed a tendency to separate according to response status along PC1, with sensitive and resistant samples forming predominantly distinct clusters despite some overlap (Figure 1B).

**Fig 1.**
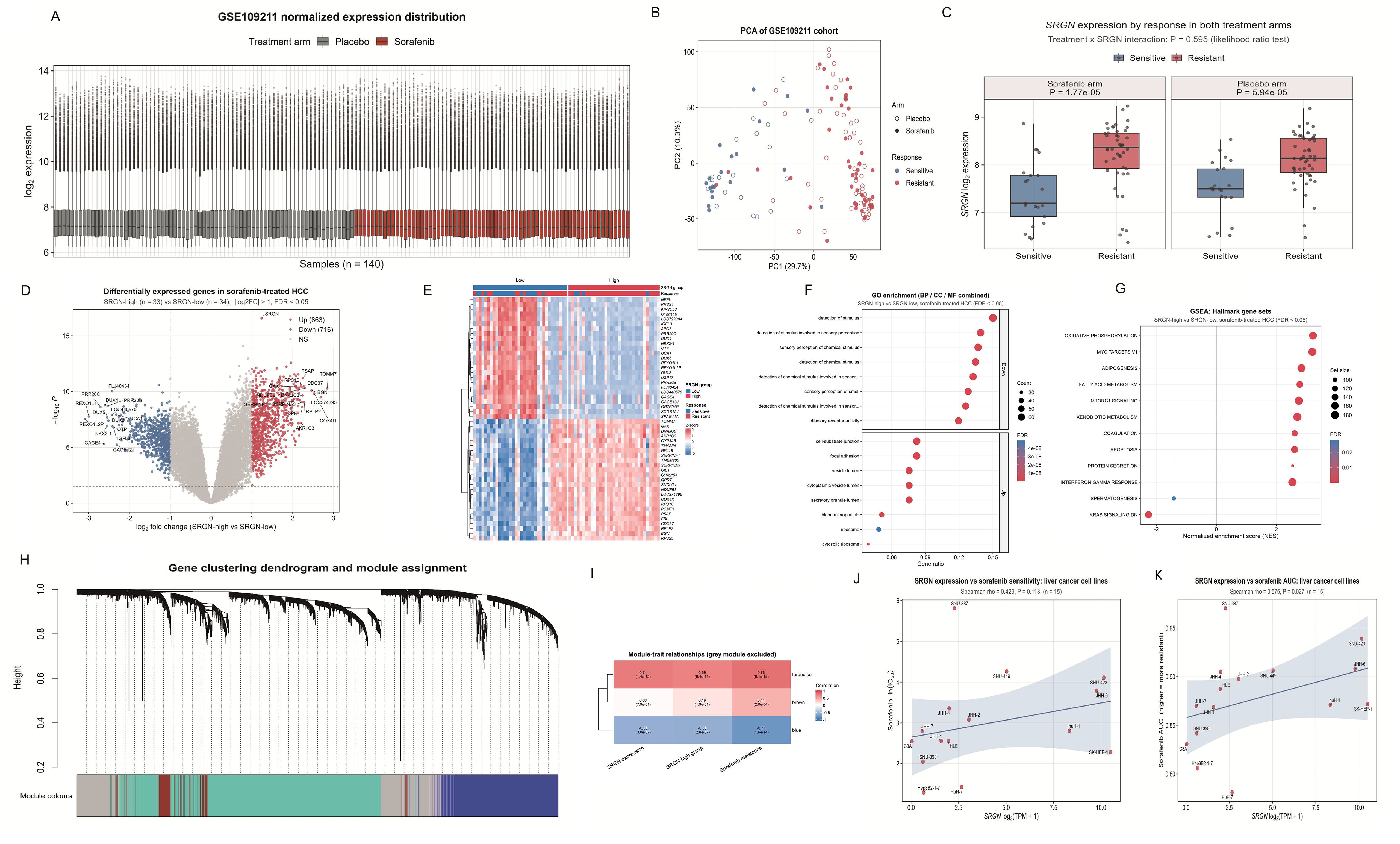
**(A)** Normalized log₂ expression distribution of all patients in the GSE109211 cohort (n = 140), stratified by treatment arm (sorafenibp vs. placebo); **(B)** Principal component analysis (PCA) of the cohort colored by treatment arm (placebo, open circles; sorafenib, filled circles) and response status (sensitive, open symbols; resistant, filled symbols); **(C)** Boxplots of SRGN expression stratified by response (sensitive vs. resistant) within sorafenib vs. placebo arm. Likelihood ratio test for the treatment-by-SRGN interaction: *p* = 0.595; **(D)** Volcano plot for single gene differential analysis of SRGN. **(E)** Heatmap of the top 50 differential genes, grouped as low *vs.* high SRGN expression, and sensitive *vs.* resistance for response to sorafenib. **(F)** Over-representation analysis (ORA) of Gene Ontology (GO) terms (biological process, cellular component, molecular function) in the sorafenib group, filtered at FDR < 0.05; **(G)** Gene set enrichment analysis (GSEA) of hallmark gene sets in the sorafenib group, using genome-wide ranking and FDR < 0.05; **(H)** GSEA of KEGG canonical pathways in the sorafenib group, filtered at FDR < 0.05. Barplot shows enriched KEGG terms. **(I)** Gene clustering dendrogram with module assignment (Module colors at the bottom) derived from co-expression analysis. **(J)** Correlation between module genes and various traits, each cell indicating the correlation coefficient and the corresponding *P* value. **(K)** Scatter plot of SRGN expression versus sorafenib sensitivity (likely measured as viability or inverse IC₅₀) in 15 liver cancer cell lines. Pearson correlation coefficient ρ= 0.429, *P* = 0.113; **(L)** Scatter plot of SRGN expression versus sorafenib area under the dose-response curve (AUC) in the 15 liver cancer cell lines. Pearson’s test ρ= 0.575, *P*= 0.027).

### 3.1 Association between sorafenib response and SRGN-high HCC

In the sorafenib-treated cohort, SRGN expression was significantly higher in the resistant group compared to the sensitive group, with a median difference of 1.17 on the log₂ scale (Wilcoxon test, P= 1.77 × 10⁻⁵). The results using logistic regression revealed that each one-unit increased in log₂-transformed of SRGN expression was associated with an odds ratio of 5.40 (95% CI: 2.78–10.51) for sorafenib resistance. This association was also observed in the placebo-treated cohort (median difference: 0.64, P= 5.94 × 10⁻⁵), and the treatment-by-SRGN interaction was not statistically significant (likelihood ratio test, P = 0.595) (Figure. 1C). Within the sorafenib-treated population, 29 of 33 (87.9%) patients in the SRGN-high group exhibited resistance, compared to 17 of 34 (50.0%) in the SRGN-low group (Fisher’s exact test, P = 0.0013).

### 3.2 Transcriptomic profiling revealed enrichment of apoptosis and **vesicles** in SRGN-high HCC

Differential expression analysis identified 1,579 genes with |log₂FC| > 1 and FDR < 0.05, of which 863 were upregulated and 716 downregulated in the SRGN-high group (Fig.1D). Median SRGN expression values are annotated for each group. Heatmap showed the top 50 differential genes between low- and high-SRGN groups, and sorafenib-sensitive and. resistant groups (Figure1E). Gene Ontology (GO) analysis revealed genes related to cell–substrate junction, focal adhesion, vesicle lumen, cytoplasmic vesicle lumen, secretory granule, and blood microparticle, etc., a significant enrichment of vesicle-associated compartments (Figure F). GSEA of Hallmark gene sets showed that SRGN-high HCC group were enriched for protein secretion, oxidative phosphorylation, MYC targets V1, etc., in addition to the apoptosis gene set suggesting enhanced apoptosis-associated transcriptional activity (Figure. 1G).

### 3.3 Association between sorafenib response and SRGN-centered co-expression modules

Weighted gene co-expression network analysis (WGCNA) was performed to identify gene modules associated with SRGN expression and sorafenib resistance. The turquoise module showed strong positive correlations with SRGN expression (r= 0.74, P= 1.4 × 10⁻¹²), SRGN-high status (r= 0.69, P= 9.4 × 10⁻¹¹), and sorafenib resistance (r = 0.78, P= 6.1 × 10⁻¹⁵). Conversely, the blue module exhibited strong negative correlations with these traits (r = −0.77 to −0.58) (Fig. H, I). The turquoise module represents an SRGN-associated co-expression network and may contain genes that contributed to SRGN-related sorafenib resistance, whereas the blue module may be associated with sorafenib sensitivity.

### 3.4 Association between SRGN expression and sorafenib response in PLC cell lines

In 15 hepatocellular carcinoma cell lines enrolled from the GDSC2 database, SRGN expression positively correlated with sorafenib half-maximal inhibitory concentration (IC₅₀), though this correlation did not reach statistical significance (Spearman ρ= 0.429, P= 0.113). However, SRGN expression showed a significant positive correlation with the area under the dose–response curve (AUC; Spearman ρ= 0.575, P= 0.0275). In a pan-cancer analysis combining 952 cell lines, SRGN expression showed only a weakly negative correlation with sorafenib IC₅₀ (ρ= −0.088, P = 0.007), suggesting that this association is tissue-specific and should not be extrapolated across cancer types.

### 3.5 YYGJ attenuated phenotypes of acquired sorafenib-resistance

Sorafenib-resistant HepG2R and Huh7R cell lines were established, and cell viability was measured by CCK-8 assay. The IC₅₀ values were significantly elevated to 29.34 μM and 25.18 μM in respective HepG2R and Huh7R cells, compared to their parental cell lines; the corresponding resistance index was 5.9 and 5.7 (Fig. 2 A, C). When combined with YYGJ, the IC₅₀ values of sorafenib were significantly decreased to 14.94 μM and 12.28 μM, respectively (Fig. 2 B, D). HepG2R+S and Huh7R+S were re-administered with sorafenib (IC_50_μM) for 48h after 24h 1μM sorafenib withdrawal. Transwell assay and apoptosis by flow cytometry were carried out in HepG2R and Huh7R. Migration and invasion were significantly increased in HepG2R+S cells, but unchanged in Huh7R+S cells compared with respective vehicle controls. The apoptosis rate was decreased in Huh7R+S, while unchanged in HepG2R+S. Cell migration and invasion were significantly suppressed, and the apoptosis rate increased by YYGJ monotherapy compared with vehicle treatment in both cell lines. The combination therapy indicated decreased invasion and migration while the apoptosis rate showed no difference between Huh7R+Y and Huh7R+S+Y group (Fig. 2E-H).

**Fig 2.**
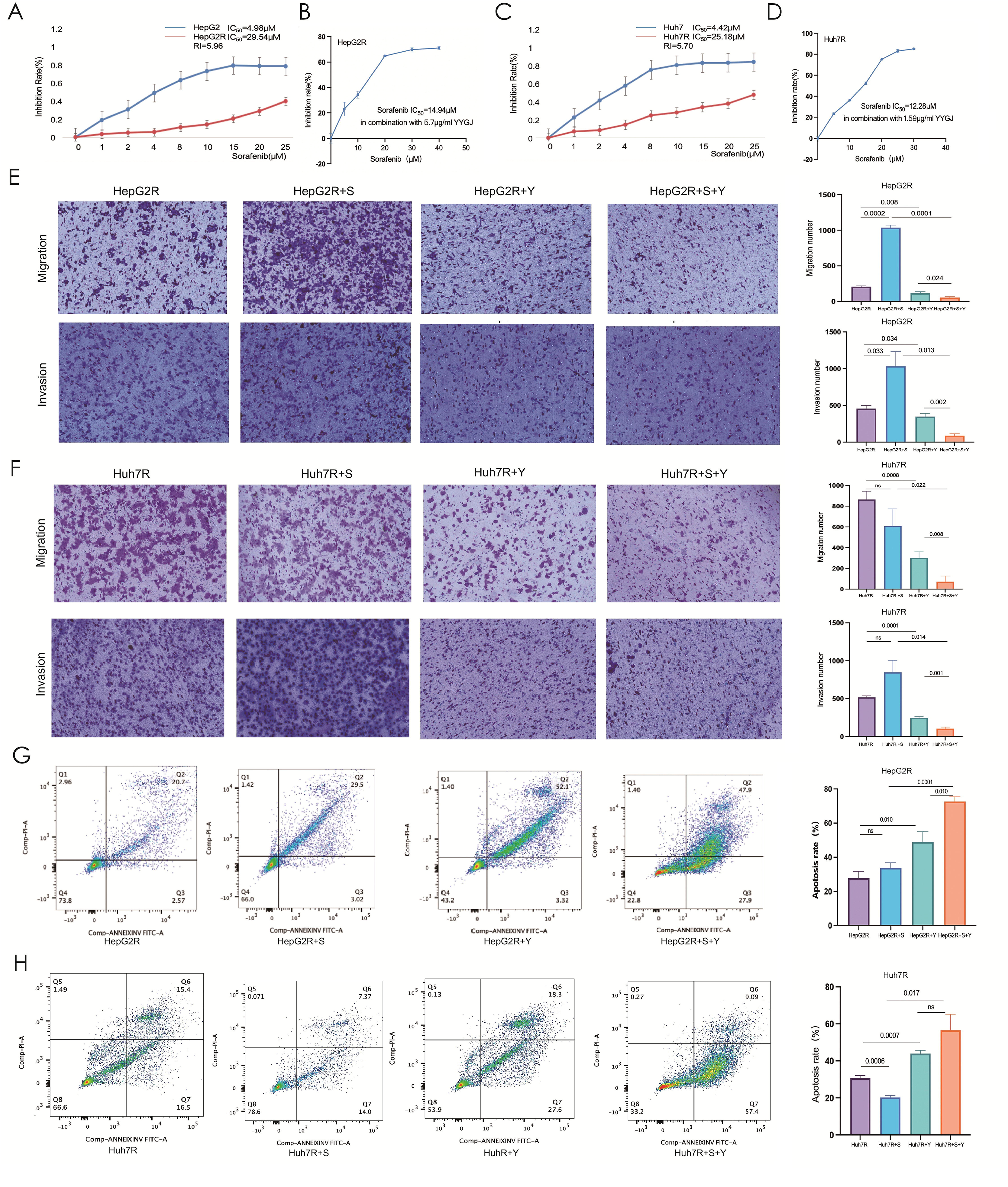
YYGJ lyophilized powder attenuated acquired sorafenib-resistant phenotypes in HepG2R and Huh7R. **(A–D)** Cell viability was assayed by CCK8 in HepG2R **(A, B)** and Huh7R **(C, D)**. **(E–F)** Migration and invasion assessed by Transwell assay in HepG2R **(E)** and Huh7R **(F)**. **(G–H)** Apoptosis assayed by flow cytometry in HepG2R **(G)** and Huh7R **(H)**. HepG2R and Huh7R were established with gradient-dose of sorafenib for six months and administered with DMSO vehicle. HepG2R+S and Huh7R+S were re-administered with sorafenib (IC_50_) for 48h after 24h sorafenib (1μmol/L) withdrawal. Y : Yin Yang Gong Ji lyophilized powder. S : sorafenib; S+Y : S in combination with Y. The latter three groups were diluted in DMSO. Data were presented as mean ± SD from three independent experiments. *P* values shown in each figure, < 0.05 as statistically significance *vs.* the corresponding control; ns: negative significance.

### 3.6 YYGJ attenuated SRGN/TGFβ2 axis in acquired sorafenib-resistant cells

To elucidate the molecular changes in acquired sorafenib-resistant cells, The levels of SRGN, TGFβ2, apoptosis-related genes (Bcl-2, Bax), the drug efflux gene ABCG2, and non-coding RNAs(lncRNA)-ROR and lncRNA-VLDLR were detected by qRT-PCR. Huh7R+S and HepG2R+S were re-exposure to sorafenib after withdrawal, significant transcriptional upregulation of SRGN, TGFβ2, ABCG2, and IncRNA VLDLR was observed compared with HepG2R and Huh7R, respectively. The levels of lncRNA ROR in HepG2R+S cells, and Bcl2 in Huh7R+S, were shown no significant difference compared with respective vehicle group. Pro-apoptotic BAX was downregulated in Huh7R+S and HepG2R+S cells. The six genes contributing to resistance were downregulated, while Bax upregulated by combination therapy (S+Y) compared with sorafenib monotherapy in both cell lines (Fig. 3A and B). By YYGJ therapy, the levels of TGFβ2, lncRNA VLDLR and ABCG2 in both cell lines, lncRNA ROR in HepG2R, Bcl-2 in Huh7R were decreased, and BAX in Huh7R increased significantly compared with vehicle therapy. However, SRGN in both cell lines, Bcl-2 and Bax in HepG2R, and lncRNA ROR in Huh7R had no significant difference from that in vehicle-treated cells. Phosphorylation and total protein levels of PI3K, p38MAPK, and Smad2 were evaluated by WB. In Huh7R+S and HepG2R+S group, significant downregulation was observed for p-PI3K and p-Smad2, while upregulation for p-p38MAPK compared with both vehicle cell lines. The p-PI3K and p-Smad2 was significantly decreased, and p-p38MAPK was elevated in either YYGJ monotherapy or combination group compared with vehicle and sorafenib monotherapy, respectively. The three total proteins remained no difference (Fig. 3C and E). Secretion of SRGN and TGFβ2 were unchanged in cell supernatants of HepG2R+S, and only SRGN secretion in Huh7R+S was increased significantly. However, by YYGJ treatment, the protein levels of SRGN and TGFβ were decreased significantly compared with respective vehicle group. Both SRGN and TGFβ2 secretion were significantly decreased by combination therapy compared with sorafenib monotherapy (Fig. 3D and F).

**Fig 3.**
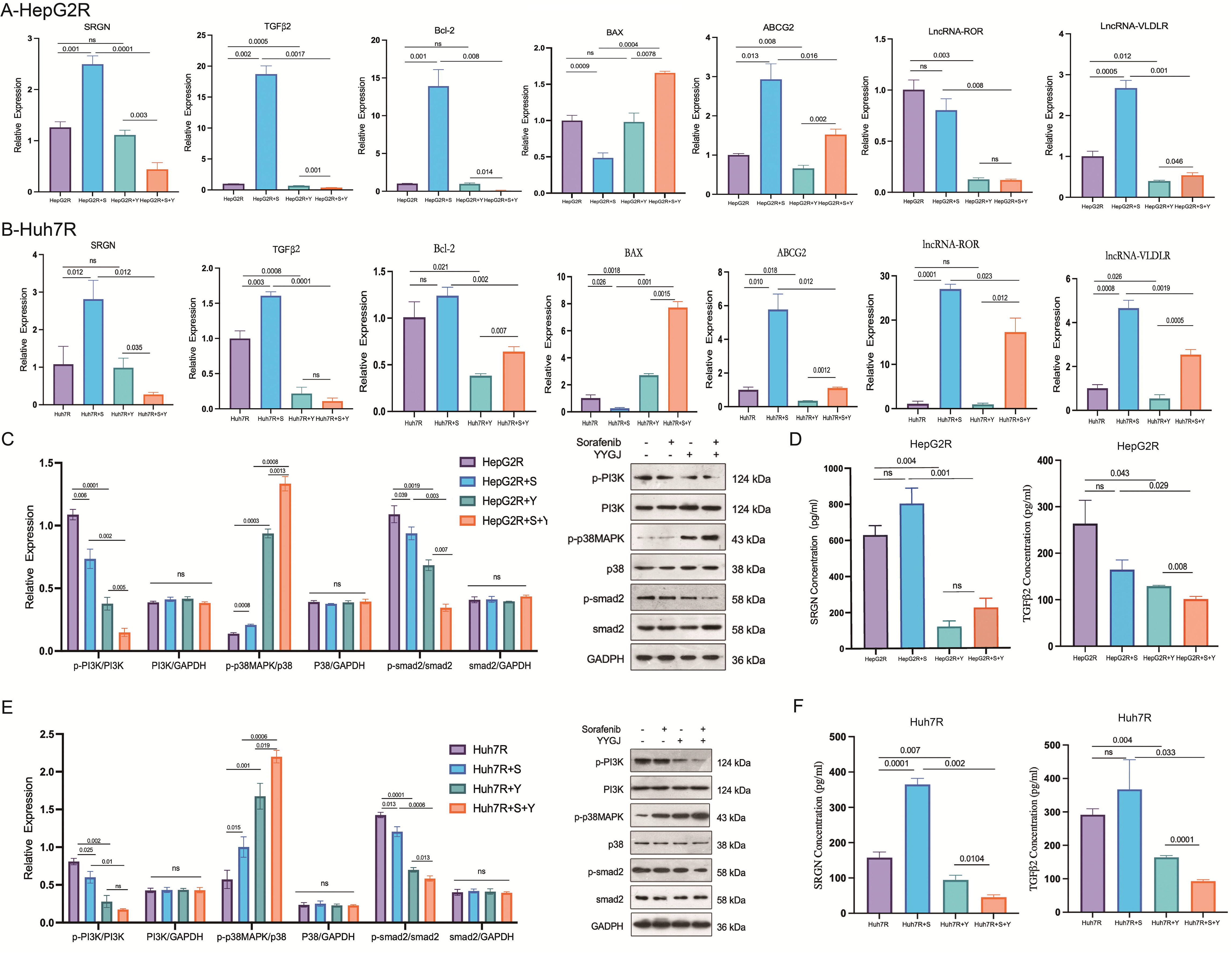
YYGJ lyophilized powder inhibited SRGN/TGF-β2 signaling pathway in HepG2R and Huh7R. **(A, B)** Relative mRNA expression of SRGN, TGF-β2, Bcl-2, Bax, ABCC2, lncRNA-ROR, and lncRNA-VLDLR examined by qRT-PCR in HepG2R **(A)** and Huh7R **(B)** cells. **(C, D)** The total and phosphorylation proteins of PI3K, p38 MAPK, and Smad2 were analyzed by western blot (WB) in HepG2R **(C)** and Huh7R **(D)** treated with sorafenib, YYGJ monotherapy, or combination therapy. **(E, F)** The levels of SRGN and TGF-β2 in culture supernatants were detected by ELISA in HepG2R **(D)** and Huh7R **(F)**. HepG2R+S and Huh7R+S were re-administered with sorafenib after sorafenib withdrawal. Data were presented as mean ± SD from three independent experiments. *P* values shown in each figure, < 0.05 as statistically significance *vs.* the corresponding control; ns: negative significance.

### 3.7 YYGJ-containing serum regulated exosomes related to SRGN

Drug-containing serum is a traditional method to study herbal formula. To explore whether YYGJ-containing serum regulated intrinsically primary sorafenib resistance, SRGN was stably overexpressed in HepG2SG cell line. Cell viabilities were detected in HepG2NC and HepG2SG cells treated with gradient dose of sorafenib and YYGJ-containing serum. Comparable IC_50_ values of YYGJ were observed between HepG2NC and HepG2SG cells (1.66% *vs.*1.36%) (Fig. 4A). Upon sorafenib exposure, HepG2SG cells displayed higher IC_50_ values than HepG2NC cells (29.37μM *vs.* 26.09μM, resistance index:1.13, suggesting that SRGN overexpression compromised therapeutic efficacy of sorafenib (Fig. 4B). In HepG2SG cells, the IC_50_ value was significantly decreased in sorafenib-YYGJ combination group compared with sorafenib monotherapy group (Fig. 4C). The IC_50_ of sorafenib was decreased in combination with TGFβ receptor inhibitor 10 μM LY2109761, with comparable efficacy of YYGJ-sorafenib therapy (5.9 μM *vs.* 4.75 μM) (Fig. 4D). Exosomes concentration and particle-size distribution were detected by NTA. A significant higher exosomes concentration was observed in HepG2SG cells compared with HepG2NC cells which was significantly reduced in both YYGJ-treated HepG2NC and HepG2SG when compared with their respective vehicle control (blank rat serum). The particle size was reduced in HepG2SG group and the YYGJ-treated HepG2NC group compared with HepG2NC group, respectively. However, no difference was shown between the HepG2SG and YYGJ-treated HepG2SG (Fig. 4E, F, H). Morphological features of exosomes were observed by TEM, implying typical cup-shaped vesicle structures in four groups (Fig. 4G). Protein levels of exosomes markers CD9, CD63 and ALIX were evaluated by WB (Fig. 4I). Exosomal levels of SRGN, TGFβ2 and P-gp were elevated in SRGN-overexpressing HepG2SG cells compared with those in HepG2NC. However, treated with YYGJ, the levels of SRGN, TGFβ2 and P-gp were significantly down-regulated in respective HepG2NC and HepG2SG (Fig. 4J, K). Overall, these data suggested that YYGJ suppressed exosome secretion, attenuated SRGN/TGFβ2 and drug efflux protein P-gp of exosomes, and may increase sensitivity to sorafenib in PLC cells. In all, YYGJ might reverse SRGN-overexpression-induced exosome dysregulation.

**Fig 4.**
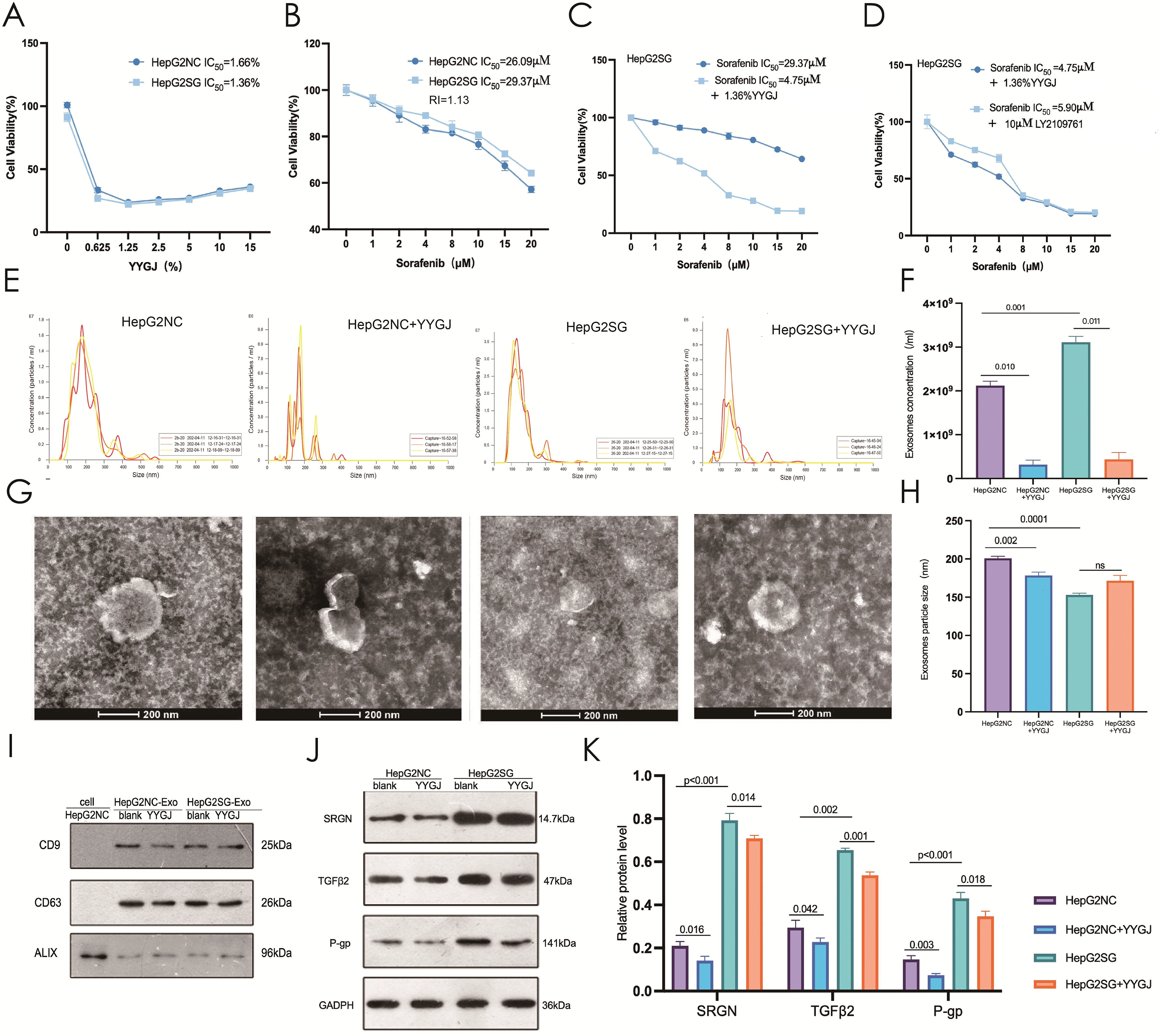
YYGJ-containing serum attenuated primary resistance to sorafenib and suppressed exosomes related to SRGN. **(A-D)** Cell viability was examined by CCK-8 assay. **(A, B)** IC_50_ values of YYGJ and sorafenib in HepG2NC and HepG2SG, respectively. **(C)** IC_50_ values of sorafenib monotherapy and sorafenib in combination with YYGJ-containing serum in HepG2SG cells. **(D)** IC_50_ value of sorafenib in combination with YYGJ *vs.* that with TGF-β receptor inhibitor LY2109761 in HepG2SG cells. **(E, F)** Particle-size distribution and concentration of exosomes were detected by NTA. **(G)** Representative TEM images of exosomes isolated from cell culture supernatants. **(H)** Quantitative analysis of exosomes particle size examined by TEM images. **(I)** Exosomal marker proteins CD9, CD63 and ALIX were analyzed by WB. **(J, K)** Quantitative analysis of of SRGN, TGFβ2 and P-gp were assessed by WB. HepG2SG: SRGN-overexpressing HepG2 cells; HepG2NC: a blank pLVX-IRES-Neo vector transfected to HepG2. YYGJ: Yin Yang Gong Ji-containing serum *vs.* blank serum as the control; Data were presented as mean ± SD from three independent experiments. *P* values shown in each figure, < 0.05 as statistically significance; ns: negative significance.

### 3.8 YYGJ attenuated exosome-mediated transmission of sorafenib-resistance

Sensitive PLC cells were treated with CM collected from sorafenib-resistant cells with or without exosomes inhibitor GW4869 and YYGJ lyophilized powder. Cell inhibition rate was significantly increased in Huh7 and HepG2 receiving CM of Huh7R treated with GW4869 or YYGJ monotherapy, compared with that from vehicle controls. It was higher in both HepG2 and Huh7 receiving CM of combination therapy (YYGJ plus GW4869) compared with GW4869 and YYGJ monotherapy, respectively (Fig. 5 A, B). Cell migratory capacities were decreased significantly in both HepG2 and Huh7 cells treated with CM of GW4869 or YYGJ-treated HepG2R and Huh7R cells compared with that of vehicle resistant ones. Compared with CM of GW4869 monotherapy, the migration cell numbers were lower in sensitive cells receiving that of combination therapy (Fig. 5C-F). The mRNA levels of SRGN and TGFβ2 were downregulation in both HepG2 and Huh7 with CM of GW4869 or YYGJ-treated HepG2R, compared with that of vehicle controls, respectively. Compared with CM of GW4869-treated HepG2R, both SRGN and TGFβ2 levels were significantly lower in combination-treated HepG2 and Huh7 groups, respectively (Fig. 5G-J).

**Fig 5.**
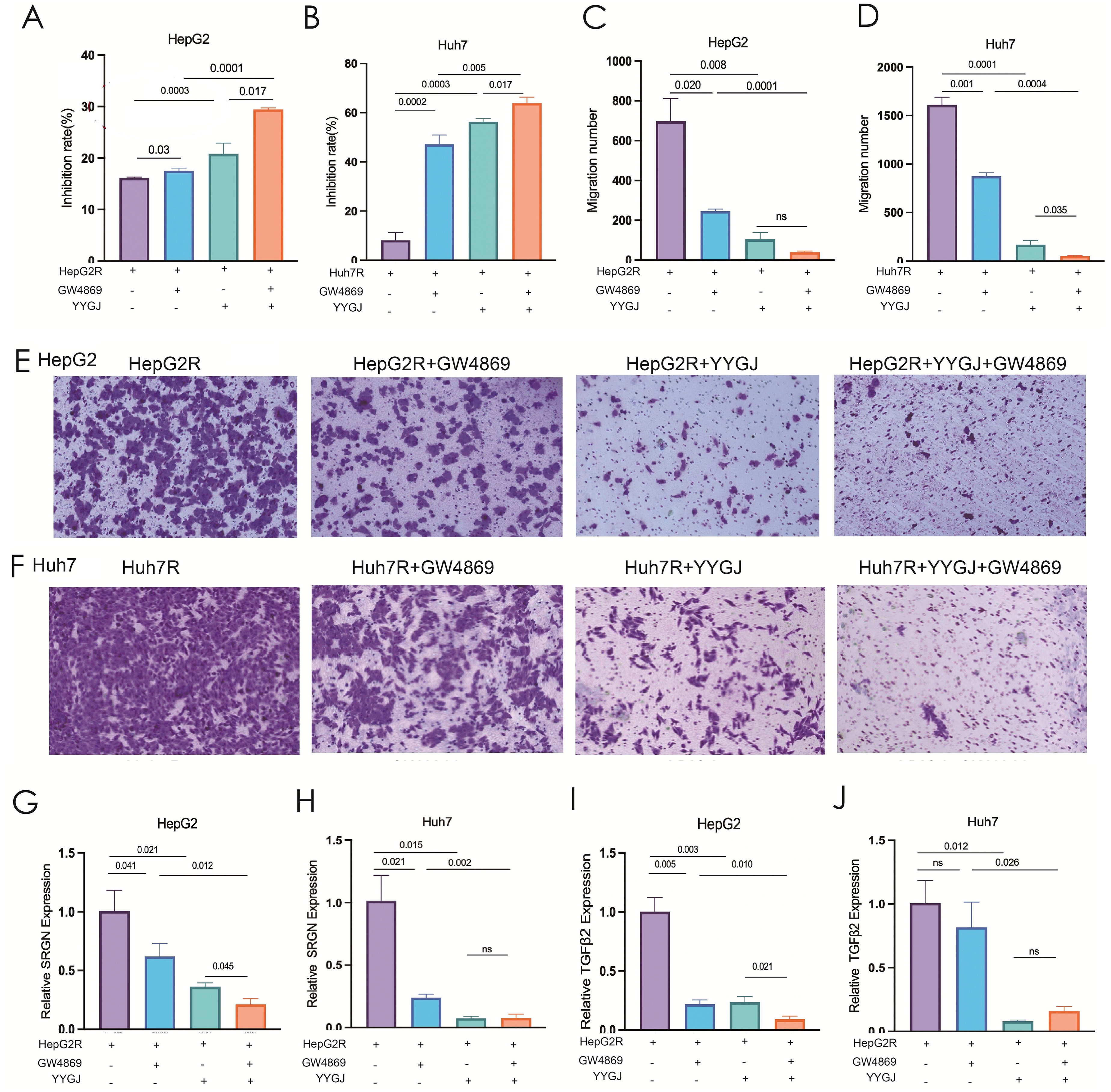
YYGJ lyophilized powder attenuated exosome-mediated transmission of resistance to sorafenib. **(A-B)** Cell proliferation inhibition rates were examined by CCK-8 assay in HepG2 **(A)** and Huh7 **(B)** cells sensitive to sorafenib. Both cell lines were treated with conditioned medium(CM) collected from four groups treated with DMSO vehicle (HepG2R or Huh7R), GW4869, YYGJ, or combination therapy. **(C, D)** The migrated cell numbers were quantified by transwell assay; representative migration images of HepG2 **(E)** and Huh7 **(F)** cells treated with CM. **(G, H)** Relative mRNA expression of SRGN and TGFβ2 was analyzed by qRT-PCR. SRGN mRNA levels in HepG2 **(G)** and Huh7 **(H)**; TGFβ2 mRNA levels in HepG2 **(I)** and Huh7 **(J)** cells treated with CM. Data were presented as mean ± SD from three independent experiments. *P* values shown in each figure, < 0.05 as statistically significance *vs.* the corresponding control; ns: negative significance.

**Fig 6.**
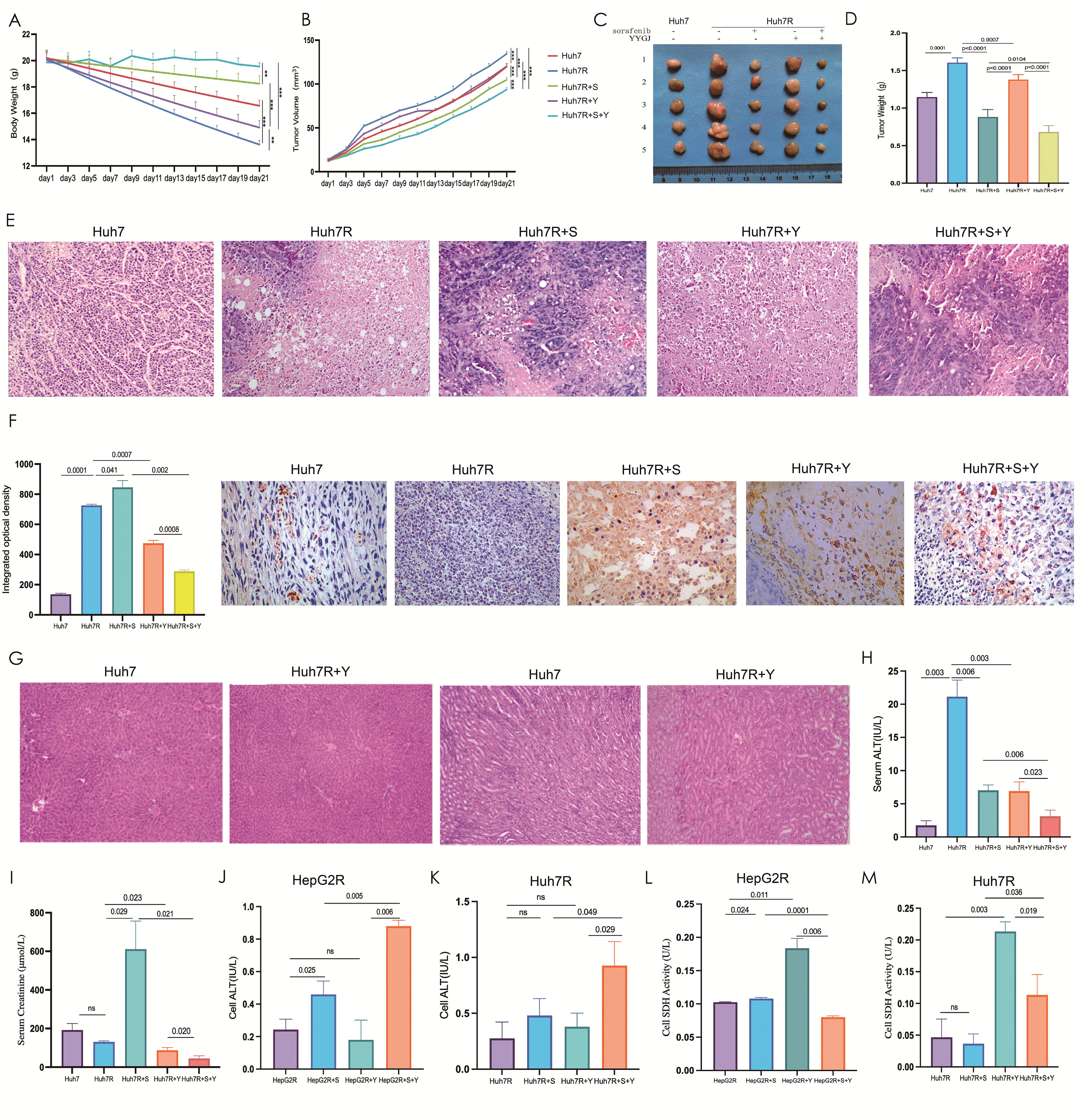
YYGJ lyophilized powder synergized with sorafenib to suppress Huh7R subcutaneous xenograft and safety evaluation. **(A-C)** Body weight, tumor weight and volume were monitored in Huh7 and Huh7R xenograft mice models. **(D)** Photographs of dissected xenograft tumors. **(E)** Histopathological characteristics of xenograft tumor tissues were analyzed by H&E staining. **(F)** SRGN IOD in tumor sections was examined by immunohistochemical staining. **(G)** Representative H&E-stained images of liver and kidney for biosafety evaluation. **(H-I)** Serum levels of creatinine and ALT were quantified by biochemical assay kits. **(J-M)** ALT expression and SDH activities in supernatants of HepG2R **(J, L)** and Huh7R **(K, M)** cells were measured by biochemical assay kits. Data were presented as the mean ± SD from three independent experiments. *P* values shown in each figure, < 0.05 as statistically significance *vs.* the corresponding control; ns: negative significance. IOD: Integrated optical density; Y : Yin Yang Gong Ji lyophilized powder. S : sorafenib; S+Y : S in combination with Y.

### 3.9 YYGJ synergized with sorafenib *in vivo* with favorable biosafety

To explore whether YYGJ lyophilized powder could reverse sorafenib resistance *in vivo*, we established parental Huh7 and Huh7R xenograft tumor models in nude mice. Tumor-bearing mice were treated with vehicle(DMSO), sorafenib, YYGJ, or sorafenib in combination with YYGJ, respectively. Dynamic changes in body weight, tumor weight and tumor volume were monitored (Figure 5A-C). The body weight was decreased significantly in the vehicle Huh7R group, followed by Huh7R+Y, Huh7, Huh7R+S, and S+Y (sorafenib plus YYGJ) treated-Huh7R groups in turn (Figure 5A). The tumor volume and tumor weight were suppressed significantly in Huh7R+Y and Huh7R+S compared with vehicle Huh7R xenografts, respectively, whereas the both indicators were suppressed the most in Huh7R+S+Y group (Fig. 5B-D). Pathological features of tumor tissues analyzed by H&E staining revealed robust tumor proliferation in the Huh7R group and enhanced anti-tumor activity following S+Y therapy (Fig. 5E). Using IHC staining, elevated SRGN IOD was observed in Huh7R tumor tissues, which further increased upon sorafenib administration, but significantly reduced by YYGJ monotherapy and combination therapy (Fig. 5F). To evaluate the safety of YYGJ, liver and kidney tissues were examined by H&E staining, and no obvious histological lesions were observed in either Huh7R or YYGJ treated-Huh7R group (Fig. 5G). Serum creatinine (Scr) and ALT levels were quantified using biochemical assays (Fig. 5H-I). The serum ALT level was increased significantly in vehicle Huh7R group, but decreased in Huh7R+S, Huh7R+Y and combination groups. Scr was increased significantly in Huh7R+S group while decreased in Huh7R+Y and combination groups. In *in vitro* experiment, the ALT levels were the highest by combination therapy in both HepG2R and Huh7R, ranked the second only in sorafenib-treated HepG2R (Fig. J, K). The activities of SDH in supernatants were increased the most significantly by YYGJ monotherapy in both HepG2R and Huh7R cells, which ranked the second in combination-treated Huh7R and in sorafenib-treated HepG2R, respectively. However, SDH activity indicated inconsistent change in both combination-treated HepG2R and Huh7R compared with sorafenib monotherapy, respectively (Fig. 5L, M).

### 3.10 YYGJ constituents

To investigate the constituents of YYGJ, serum samples collected from xenograft mice model at the experimental endpoint (On day 28 after inoculation) were subjected to ultra-performance liquid chromatography coupled with quadrupole time-of-flight mass spectrometry (UPLC-Q-TOF-MS) (Fig.7A-D). High concordance among chromatographic trends indicated favorable reproducibility and dependable findings. As shown in Supplementary Table. 4, a total of 30 putative prototype components and metabolites were matched in mice serum, all with mass accuracy deviations within 10 ppm. These constituents related to YYGJ could be categorized into several major classes: ginsenosides (ginsenoside F1, 20(R)-ginsenoside Rh2, ginsenoside Rd, and ginsenoside Ro), flavonoids and their glycosides (isorhamnetin, isoquercitrin, isorhamnetin-3-O-glucoside, naringin, hesperetin 7-neohesperidoside, and (-)-arctigenin), alkaloids (magnoline (Fig.7E), evodiamine(Fig.7F), trigonelline, magnoflorine, and (S)-scoulerine), organic acids (succinic acid and trans-aconitic acid), as well as sesquiterpene lactones (costunolide), gingerols, and triterpenoids (soyasapogenol E) etc.

**Fig 7.**
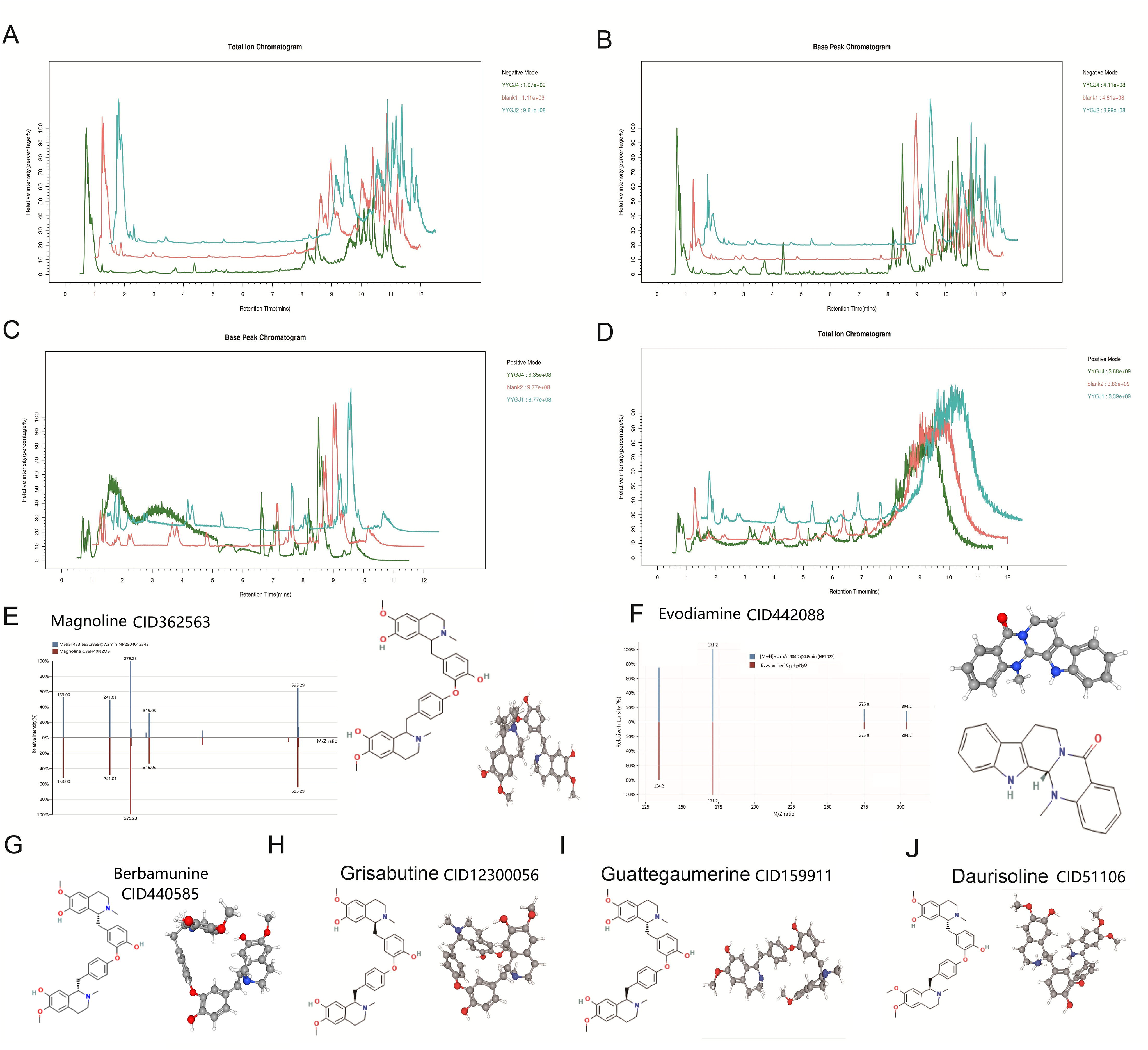
**(A,B)** Base peak chromatograms (BPCs) and **(C, D)** total ion chromatograms (TICs) acquired in negative and positive ionization mode, respectively. Horizontal axis: retention time; vertical axis: ion intensity; the values in the upper-right corner of each panel: the maximum ion intensity recorded for the corresponding sample. Red line: blank mice serum; blue line: YYGJ-containing serum; green line: lyophilized powder. (E, F): Magnoline and evodiamine MS/MS mirror plot. G-K: 2D and 3D structures of magnoline, grisabutine, guttegaumerine (*dauriciline*), and daurisoline derived from pubChem. The prior three are diastereomers sharing the same molecular formula (C₃₆H₄₀N₂O₆) and MW (596.7 g/mol). In contrast, daurisoline has an additional methoxy group with a molecular formula of C₃₇H₄₂N₂O₆.

**Figure 8.**
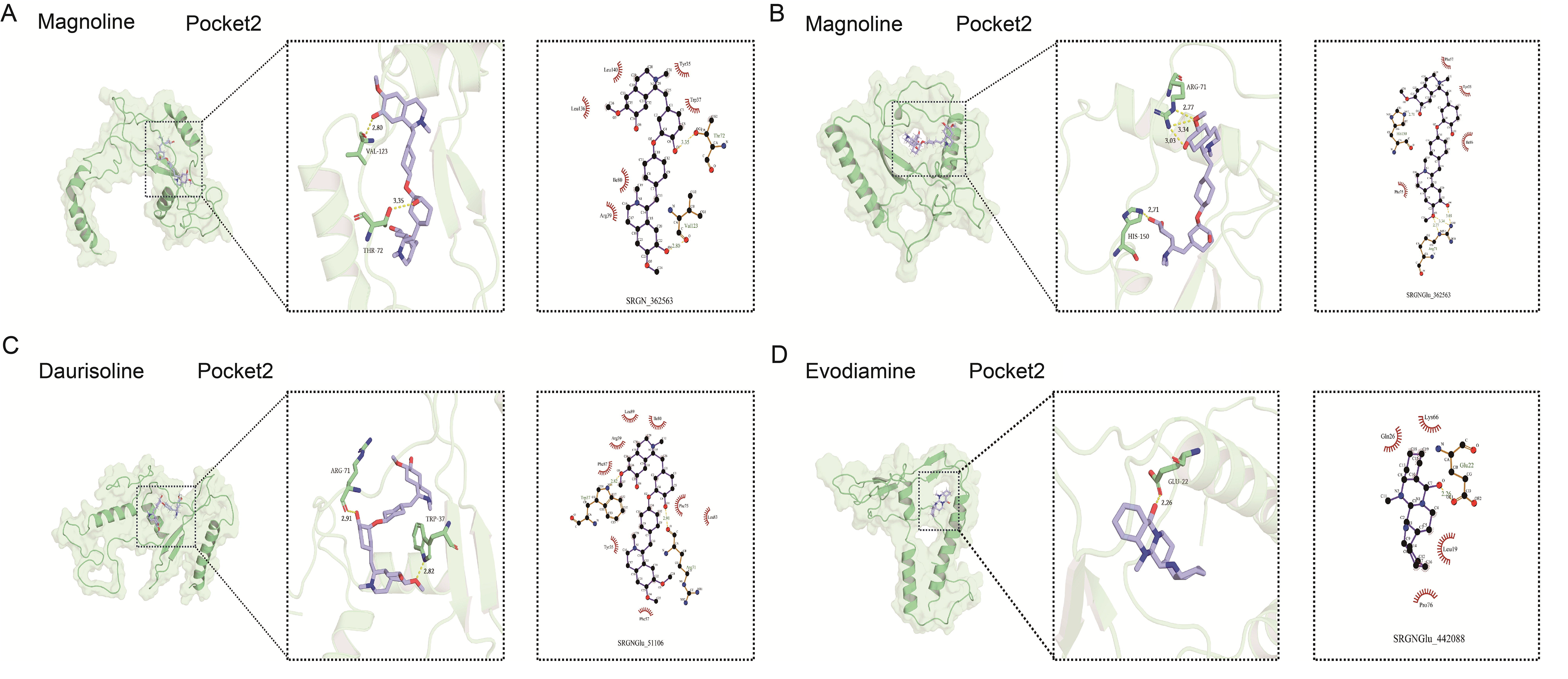
(A-D) Constituents screening for targeting to SRGN protein. The docking of magnoline with SRGN non-glycosylated protein **(A)**. Magnoline **(B)**, daurisoline **(C)** and evodiamine **(D)** with SRGN glycosylated-protein.

### 3.11 Molecular docking and molecule dynamics simulation

AlphaFold2 (https://alphafold.ebi.ac.uk) or RCSB PDB (https://www.rcsb.org) were employed to download the protein structures. Using CB-Dock2-based cavity detection docking, Five YYGJ constituents were identified exhibiting binding score ≤ −7.0 kcal/mol (moderate-to-strong affinity) against the above targets (Supplementary Table. 5). All five components bound to PI3K, with binding score below −8.0 kcal/mol. Among them, magnoline demonstrated the strongest binding affinity across all seven targets: PI3K (−10.5), p38 MAPK (−8.9), Smad2 (−8.7), Bcl-2 (−8.1), and BAX (−7.9). Notably, magnoline showed superior binding to SRGN (−9.1) compared with daurisoline (8.6). Although evodiamine bound to these targets, its affinities were uniformly weaker than those of magnoline. The remaining three constituents displayed variable binding potencies toward different targets.

Four systems of MD have been analyzed and showed stable binding during 100 ns MD simulations : magnoline-SRGN, magnoline, evodiamine and darisoline-glycosylated SRGN (SRGNGlu) descending sequentially. The late-stage plateau of RMSD indicated that the system has completed conformational adaptation and reached kinetic equilibrium, the ligand has not dissociated from the active pocket (Fig. 9A). Rg indicated that the quantity characterized the overall spatial compactness of the protein–ligand complex. A narrow, stable oscillations indicated that the complex undergoes neither large-scale expansion nor collapse, and that the three-dimensional folded structure of the protein remains stable (Fig. 9B). RMSF is the flexibility fluctuations of individual amino acid residues in SRGN. Peaks correspond to highly flexible loop regions or free termini of the protein, whereas the low fluctuations of residues corresponding the ligand-binding pocket indicate that ligand binding enhanced interfacial rigidity (Fig. 9C). Hydrogen bonds for sustaining the binding between the protein and ligand throughout the simulation. Magnoline-SRGN system had more hydrogen bonds than another three systems [Fig. 9D]. SASA, solvent-accessible surface area (nm²) (Fig. 9E). Time evolution of secondary structure showed the proportions of α-helices, β-sheets, loops, and other secondary-structure elements vary over the simulation time (Fig. 9F). FEL showed this two-dimensional free energy contour plot uses RMSD and Rg as reaction coordinates (Fig. 9G).

**Figure 9.**
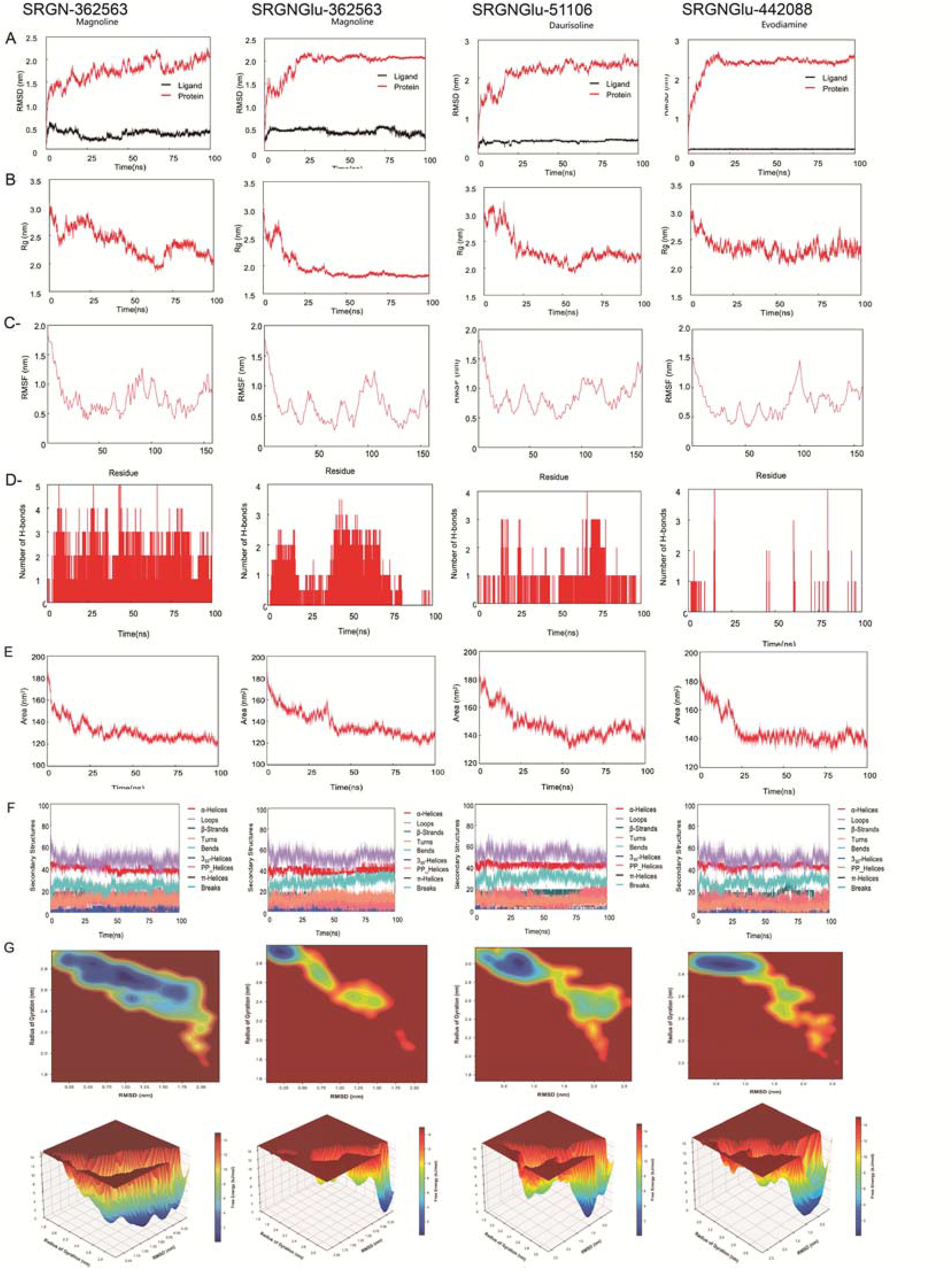
(A-D) Molecular dynamics simulations of four constituent-SRGN complexes. **(A)** Magnoline-non-glycosylated SRGN complex, **(B)** magnoline-glycosylated SRGN complex, **(C)** evodiamine-glycosylated SRGN complex, **(D)** daurisoline-glycosylated SRGN complex. The black curve is the medication monomer, and the red curve is SRGN protein.

## 4 Discussion

In the prior study, SRGN was an unfavorable prognostic factor in advanced stage HCC, and SRGN expression were detected by immunohistochemical assay, flow cytometry, or ELISA(Zhang et al., 2025, He et al., 2013, Li et al., 2021). However, GSE109211 cohort was enrolled early-stage HCC patients who underwent surgical resection. The cohort comes from the phase III randomized controlled trial STORM, using Affymetrix microarray profiling for gene expression analysis. But GSE109211 doesn’t provide follow-up times. So survival analysis was not conducted. In both the TCGA-LIHC cohort (28 patients) and the GSE14520 cohort (221 patients) treated with sorafenib, OS showed no difference when grouped by the median expression of SRGN (data not shown).

The present study demonstrates that high SRGN expression may be served as a potent predictor for poor efficacy of sorafenib and early postoperative recurrence rather than an independent survival predictor in early-stage HCC patients. As the treatment-by-SRGN interaction had no difference between sorafenib group and placebo group, SRGN was not a specific factor for resistance to sorafenib. SRGN expression levels may reflect the intrinsic malignant potential of HCC.

GO analysis showed that genes in the SRGN-high group were enriched in cell–substrate junction/focal adhesion and vesicle/granule/microparticle-related terms. This is consistent with the characteristic of SRGN as a secreted proteoglycan and released into the ECM (Korpetinou et al., 2014). By GSEA analysis, gene enrichment of apoptosis and the metabolic reprogramming— characterized by enhanced oxidative phosphorylation and fatty acid metabolism, supported a highly proliferative and metabolically active resistance phenotype (Li et al., 2026, Bai et al., 2019). Whether SRGN mediates these mechanisms warrants further investigation.

According to the analysis of GDSC2 database, AUC is a more robust pharmacodynamic metric than single-point IC₅₀. The result provided in vitro validation of the clinical results that higher SRGN expression corresponded to reduced sorafenib sensitivity. HepG2/C3A and Huh7 with low SRGN expression are the two most sensitive cell lines to sorafenib. All along, both HepG2 and Huh7 have been usually used for inducing acquired resistance to sorafenib.

The successful establishment of resistant cell lines was confirmed by IC_50_ 5 times that of the sensitive cell lines, and further supported by the sustained aggressive phenotypes upon sorafenib withdrawal, even the enhanced migration and invasive capacities, and decreased apoptosis upon re-challenge with sorafenib. Xenografts of Huh7R were larger than that of Huh7 in nude mice. The sorafenib-resistant cell line also exhibited cross-resistance to cisplatin and 5-fluorouracil, displaying a multidrug resistance (MDR) phenotype. The transcript levels, including SRGN, TGFβ2, lncRNA-VLDLR, lncRNA-ROR, BCL2, and ABCG2, and the secretion of SRGN and TGFβ2, were maintained or significantly elevated. Concomitantly, BAX expression was reduced. The results were consistent with the resistant phenotypes. Although treatment with higher concentrations of sorafenib reduced PI3K and Smad2 phosphorylation and induced p38 activation, it failed to restore sorafenib sensitivity, potentially owing to drug efflux, the absence of apoptosis induction, and sustained transcriptional and secretory adaptations.

YYGJ suppressed phenotypes of acquired sorafenib resistance. The hyper-activated SRGN/TGFβ2 signaling cascade was suppressed by YYGJ monotherapy, downstream PI3K, Smad2 and p38 MAPK signaling molecules were modulated, which might contribute to attenuate sorafenib resistance in PLC cells.

Peripheral blood SRGN levels are elevated in cancer patients(Lian et al., 2025, Li et al., 2021, He et al., 2014). The signaling pathways activated by SRGN include downstream FAK/CREB/YAP (Zhang et al., 2020), MAPK/β-catenin (Cao et al., 2021), or ERK1/2, p38, PI3K/AKT etc., signaling in LN-18 glioblastoma cells (Manou et al., 2020).

TGF-β signaling plays a central role in inflammation, fibrogenesis, immune regulation, and tumor progression *via* canonical Smad2/3-dependent transcription and non-canonical signaling (Chen et al., 2019). One major branch of this network involves TGF-β-dependent receptor tyrosine kinase (RTK)–PI3K–AKT signaling. And acquired sorafenib-resistant HCC cells exhibit increased PI3K/AKT activity, upregulation of P-gp, enhanced EMT and decreased apoptotic sensitivity (Chen et al., 2011, Dong et al., 2017). Dysregulation of p38 MAPK-dependent stress responses may constitute another branch of this resistance network. Kang et al. found that low-concentration sorafenib (10 μM) suppressed p38 phosphorylation. TGF-β knockdown restored this phosphorylation and increased HCC cell sensitivity through p38-associated cell-death signaling (Kang et al., 2017). However, p38 inhibition has been reported to overcome venetoclax resistance in chronic lymphocytic leukemia cells (Avsec et al., 2022). Therefore, reduced p38 phosphorylation should be a model-specific feature of sorafenib resistance. Additionally, TGF-β reduced the sensitivity of HCC cells to sorafenib may involve the stress-responsive long non-coding RNA linc-ROR and linc-VLDLR (Takahashi et al., 2014, Takahashi et al., 2014), *e. g.,* a positive feedback loop between TGFβ signaling pathway and lincROR (Lee et al., 2023).

The present phenomenon in both HepG2R and Huh7R should be distinguished from drug-tolerant persister (DTP) cells. DTPs arise as a subpopulation within initially drug-sensitive cells, survive otherwise lethal treatment through reversible and predominantly non-genetic adaptations, and regain proliferative capacity and drug sensitivity following treatment withdrawal (Sharma et al., 2010, Lopez-Gonzalez et al., 2026). In contrast, the present experiments were performed following drug withdrawal in acquired sorafenib-resistant cell lines, then undergoing a large dose of drug re-challenge, no evidence of re-sensitization is available. Therefore, our findings are more consistent with “persistent acquired resistance accompanied by residual pathway responsiveness” (PARRPR) than with a classical reversible DTP state. Additionally, except for SRGN in Huh7R and Huh7R+S, the increased mRNA levels of TGFβ2 and SRGN did not necessarily correspond to their translational abundance between vehicle and sorafenib monotherapy.

Polysome profiling revealed global translation repression in HepG2, Huh7, and other HCC cell lines treated with 10 µM sorafenib for 12 h, accompanied by translational upregulation of genes related to adaptation and survival and downregulation of mitochondrial metabolism (Contreras et al., 2025). Sorafenib has been reported to induce stress granule (SG) in which elevated transcript abundance fails to translate into protein output or signaling activity (Kong et al., 2026). In SRGN-high, sorafenib-treated HCC, Go enrichment indicated SRGN was correlated with vesicle /granule/microparticle. Whether SRGN regulates SG warrants further investigation. In addition, decreased protein secretion or enhanced protein degradation cannot be excluded.

We previously established HepG2SG cells with stable SRGN overexpression, which exhibited enhanced malignant phenotypes, including proliferation, migration, invasion, tumor angiogenesis, and tumorigenicity in nude mice, along with poorer response to sorafenib *in vitro* and *in vivo*(Lian et al., 2025). These findings were consistent with the clinical results that SRGN-high HCC showed poor RFS to sorafenib. SRGN exerted its functions through extracellular secretion (Yan et al., 2023, Manou et al., 2020). And GSE109211 showed high SRGN expression was associated with vesicles. Then, exosomes were investigated in SRGN-overexpressing HepG2. The NTA results demonstrated that HepG2SG-secreted exosomes at significantly higher concentration and smaller particle size compared with HepG2NC cells, suggesting enhanced exosome biogenesis and release capacity, and the small-sized exosomes that might potentiate intercellular communication to promote malignant progression within the tumor microenvironment (TME). The exosomes were characterized by intrinsically elevated SRGN, TGF-β2, and P-gp which may be shuttled to sensitive cells.

Formulae-containing serum remains the classical approach to study TCM prescription today since it has been validated (Iwama et al., 1987). Compared with blank serum as vehicle control, YYGJ-containing serum not only suppressed the proliferation of HepG2SG but also dramatically decreased the expression of the exosomal proteins. The exosomes-mediated sorafenib resistance also occurred in acquired resistant cell lines. YYGJ lyophilized powder could still suppress the intercellular transmission.

After biogenesis and release of exosomes were inhibited by GW4869, the proliferation and migration were decreased in HepG2 and Huh7 receiving CMs from HepG2R+S and Huh7R+S, respectively. The similar efficacy was indicated by YYGJ monotherapy. SRGN/TGFβ2 transcription was decreased in receipt HepG2 sensitive cells. The positive-loop back may be interrupted. Notably, SRGN/TGFβ2 transcription was not observed in Huh7 cells treated with CM of GW4869, YYGJ, or combination-treated Huh7R, with relative expression levels below the detection limit of qPCR (Ct > 35), by which transmission may be not enough to trigger SRGN/TGFβ2 transcription in Huh7 cells. However, CMs from three corresponding HepG2R groups could induce SRGN/TGFβ2 transcription in Huh7.

In the present study, xenografts derived from *in vitro* sorafenib-resistant Huh7R cells (RI= 5.7) showed enhanced tumorigenicity, yet sorafenib at a clinically equivalent dose still significantly suppressed tumor growth. The retained *in vivo* drug responsiveness may attribute to following factors. A RI of 5.7 represents moderate resistance showing partial response to sorafenib. Sorafenib exerts a substantial antitumor effect through inhibition of tumor angiogenesis, which is independent of tumor-cell-intrinsic resistance and absent in 2D culture. Hu et al. showed that genuine *in vivo* resistance is mediated by alternative angiogenic switching (Hu et al., 2018). Conventional 2D cultures are lack of stromal interactions and microenvironmental drivers of drug resistance. And the resistance mechanisms are often inconsistent between *in vitro* and *in vivo* models (Cabral et al., 2020, Tian et al., 2022). In all, the moderate *in vitro* resistance of Huh7R reflected a cell-intrinsic, exposure-driven phenotype.

The elevated SRGN expression observed in clinical cohorts with sorafenib resistance, together with its inducible upregulation in acquired resistant cells and xenograft mice model, may provide a dynamic monitoring in sorafenib therapy. YYGJ monotherapy, or synergy with sorafenib could suppress Huh7R subcutaneous xenograft growth and exhibited a favorable safety *in vivo*. SRGN expression in tumor tissues was suppressed significantly. YYGJ-containing serum consists of herbal prototypes and metabolites of which constituents may have antitumor efficacy targeting SRGN.

Several constituents related to YYGJ has been reported anti-HCC activity or chemosensitization properties, including ginsenoside Rd (Yang et al., 2021), evodiamine (Li et al., 2018), costunolide(Mao et al., 2019), and isorhamnetin(Liu et al., 2025), were detected in the circulation, implying that these constituents may contribute to the pharmacological efficacy of YYGJ. The ginsenoside series (ginsenoside F1, 20(R)-ginsenoside Rh2, ginsenoside Rd, ginsenoside Ro) are characteristic components originating from Panax ginseng (Ginseng, Renshen)(Hou et al., 2021). Evodiamine is a well-recognized constituent derived from Evodia rutaecarpa (Wuzhuyu) (Lin et al., 2024). (S)-scoulerine detected in serum represents a signature isoquinoline alkaloid derived from Corydalis yanhusuo (Yanhusuo) (Yu et al., 2027), Coptis chinensis (Liu et al., 2021), or Croton flavens (Badou)(Eisenreich et al., 2003). Magnoflorine was identified as primarily originating from Coptis chinensis (Huanglian)(Yang et al., 2021) and Magnolia officinalis(Houpo) (Guo et al., 2019). An important matching constituent was mangnoline (C36N40N2O6, MW596.7, pubMedCID362563, CAS: 6859-66-1), a bisbenzylisoquinoline alkaloid (BBIQA).

The results of molecular docking revealed that YYGJ components showed the "multi-component, multi-target" characteristic. The binding profile of magnoline suggested its potential to simultaneously bind to above targets except for TGFβ2, consistent with the "one drug, multiple targets" paradigm. Drug-likeness assessment with TCMSP and Swiss ADME showed that magnoline has acceptable drug-likeness, with high GI absorption and compliance with Veber and Egan rules, though its MW >500 Da violates Lipinski’s rule.

Magnoline was extracted from Magnolia fuscata Andr. by Proskurnina, N. F.and Orekhoff, A. P., and synthesized in 1967(Kametani et al., 1967). It was shared with English/Chinese name with other magno-family members, *e.g.,* magnolin (木兰脂素C_23_H_28_O_7_), magnoloside (木兰苷C_29_H_36_O_15_), and magnoflorine(C_20_H_24_NO_4_^+^, 木兰碱/木兰花碱) (Fan et al., 2013, Sun et al., 2018). The isomers of magnoline are berbamunine (Ameer et al., 2026), grisabutine (Sergent et al., 2022), and guattegaumerine (=dauriciline) which inhibited MDR1/P-gp(Ahmad and Cava, 1977).

Four compounds (daurisoline, baicalin, sorafenib, and regorafenib) were identified to bind SRGN with high affinity. However, sorafenib showed poor efficacy in HCC related to SRGN(Zhang et al., 2025) . BBIQA daurisoline (C_37_H_42_N_2_O_6_, isolated from menispermum dauricum) has been reported inhibiting HCC via restraining autophagic flux(Xue and Liu, 2021, Zhang et al., 2021), or disrupting vasculogenesis formation via RhoA/ ROCK2-mediated suppression of AKT and ERK-p38 MAPK pathways, then sensitizing cisplatin or sorafenib treatment. Other candidates are paliperidone and risperidone targeting glioblastoma stem cells (Lu et al., 2025).

According to MD stimulations, all three ligands (magnoline, daurisoline and evodiamine) maintained stable binding to the glycosylated SRGN (SRGNGlu) throughout the 100-ns simulations. The 362563 complex exhibited the highest stability: its free energy landscape displayed a single deep basin, and formed the most average number of hydrogen bonds.

The results of MD stimulations revealed a modification-dependent shift of the 362563 binding sites on SRGN. A significant characteristic was that the average number of hydrogen bonds was reduced in magnoline-SRGNGlu and sulfated SRGNGlu compared with magnoline-SRGN. In the unmodified SRGN, compound 362563 primarily interacted with Thr-72 and Val-123. Upon glycosylation (SRGNGlu), the binding sites shifted to interactions with Arg-71 and His-150. However, the sulfated state (SulSRGNGlu) shifted to N-terminal-domain pocket, predominantly interactions with Leu-70 and Arg-71. In all, the results implied a structural basis sufficient for functional studies although binding energy reflected only thermodynamic affinity and could not predict *in vivo* efficacy.

Scr was increased significantly in Huh7R+S group maybe the renal toxicity was caused by sorafenib. ALT in serum and *in vitro* experiment showed different trends and significance. The prior implied xenograft of HCC cells may target to damage normal liver function. Sorafenib, YYGJ and combination therapy inhibited xenograft lesions, and then ALT may decrease in the three groups. In*-vitro* Huh7R and HepG2R, ALT upregulation suggested significant necrosis induced by combination therapy which promoted toxicity using doses of IC_50_ of both sorafenib and YYGJ. Overall, YYGJ could protect normal liver-and kidney function. Succinate dehydrogenase (SDH) serves as a biomarker of mitochondrial function and cellular bioenergetics status, and its downregulation is correlated with unfavorable clinical outcomes in HCC (Tseng et al., 2018, Li et al., 2019). SDH activity was elevated in both sorafenib-resistant cell lines following TCM treatment, suggesting partial redirection of energy metabolism toward oxidative phosphorylation. Upregulated SDH may dampen the glycolytic program that sustains resistance (Selak et al., 2005, Li et al., 2026). The upregulation of SDH by YYGJ may imply the change of mitochondrial activity which could contribute to attenuating drug resistance.

Zhang H et al., reported BBIQA, including dauricine and daurisoline, had robust affinity and inhibition on P-gp and plasma protein. Both BBIQA and evodiamine may induce renal and liver toxicity (Yang et al., 2024, Zhang et al., 2021), of which a structure of p-methylene phenol may cause liver toxicity.

Toxicological evaluation of magnoline remains lacking; given its p-hydroxybenzyl motif—a known quinone methide precursor in BBIQA—chronic safety warrants further study. However, the safety evaluation was indicated in YYGJ-treated group, suggesting other constituents may contribute to the protection.

There were some limitations in the study. Firstly, no in-stock supply for magnoline was used for verifying the binding with SRGN maybe for confused English name/Chinses name. For limited computational capacity, the glycosylation and sulfation of SRGN were not completely introduced for MD simulations. The positive feedback loop SRGN/TGFβ axis was not deeply studied, *e.g*., SRGN protein was decreased by YYGJ while *SRGN* transcription were not affected.

In all, we provide the first clinical evidence that high SRGN predicted sorafenib resistance in HCC, facilitating the targeted therapy selectively, or in combination strategy against SRGN-high HCC. An SRGN/TGFβ2 feedback loop sustained acquired resistance to sorafenib and spread via exosomes. This loop was suppressed by YYGJ of which magnoline is a novel potential drug candidate for targeting SRGN. It is previously unreported the dynamic evidence that sulfation- and glycosylation-dependent conformational changes shift the binding sites toward the N-terminal domain of SRGN.

**Table 1.** Herbs consists of Yin Yang Gong Ji (YYGJ)

| Latin name | voucher specimen no. | Chinese name | Weight (g) | Origin |
|---|---|---|---|---|
| Gleditsiae Spina | - | Zaojiao | 180 | Zhejiang |
| Fructus Evodiae | 231201 | Wuzhuyu | 30 | Xinhui,Jiangxi |
| Zingiberis Rhizoma | 240101 | Ganjiang | 30 | Qujing,Yunnan |
| Cinnanmomi Cortex | 240101 | Rougui | 30 | Luoding,Guangdong |
| Aconiti Radix | 231201 | Chuanwu | 30 | Jiangyou Sichuan |
| Coptidis Rhizoma | 240102 | Huanglian | 24 | Shizhu,Chongqing |
| Arum Ternatum Thunb. | 231201 | Banxia | 24 | Longnan Gansu |
| Citri Grandis Exocarpium | 240101 | Huajuhong | 24 | Huazhou,Guangdong |
| Poria cocos (Schw.) Wolf | 240201 | Fuling | 24 | Liuan,Anhui |
| Arecae Semen | 240101 | Binlang | 24 | Dunchang Hainan |
| Magnolia Officinalis Rehd Et Wils . | 240101 | Houpu | 24 | Guilin,Guangxi |
| Aurantii Fructus Immaturus | 240301 | Zhishi | 24 | Fuzhou, Jiangxi |
| Acoritataninowii Rhizoma | 240301 | Shichangpu | 24 | Tongjiang,Sichuan |
| Corydalis Rhizoma | 240101 | Yanhusuo | 24 | Panan, Zhejiang |
| Panax Ginseng C. A. Mey. | 231001 | Renshen | 24 | Baishan,Jilin |
| Linderae Radix | YPB3J0001 | Chenxiang | 24 | Baoting,Hainan |
| Succinum | 230301 | Hupo | 24 | Guangxi |
| Platycodon Grandiforus | 240101 | Jiegeng | 24 | Kunming,Yunnan |
| Crotonis Semen Pulveratum | - | Badoushuang | 15 | Bozhou, Anhui |
| Zingiber Officinale Roscoe | - | Shengjiang | 10 | Qingyuan,Guangdong |

**Table 2.**
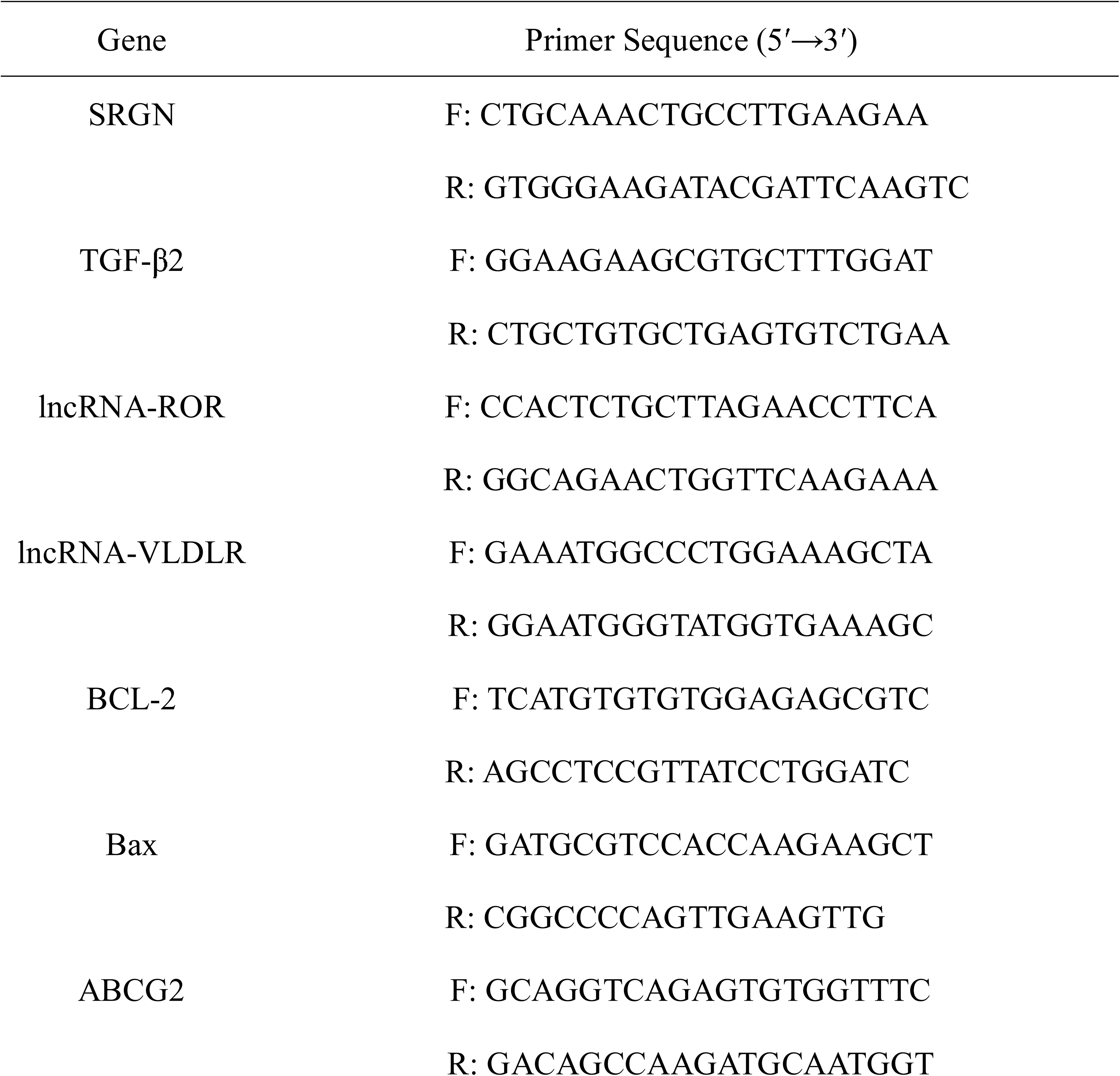
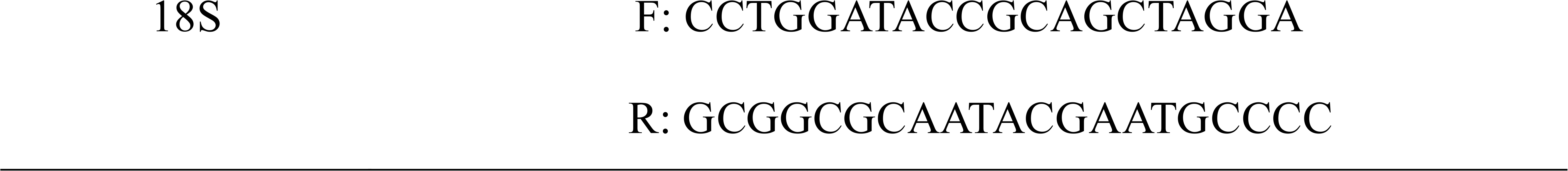
Primer sequences used for qRT-PCR.

**Table 3.** Reagent preparation of YYGJ and sorafenib for in vivo experiment

| **Item** | **YYGJ** | **Sorafenib** |
|---|---|---|
| Human dosage | 6g / 70kg / dose / day | 0.4g / 70kg / dose × 2 doses / day |
| Mouse dosage | 0.78g / kg | 0.104g / kg |
| Animal body weight | 20g | 20g |
| Dosing volume | 0.2mL | 0.2 mL |
| Drug weight per unit | 6g / pill | 0.2g / Tablet |
| Mouse dose per day | 15.6mg / mouse | 2.08mg / mouse |
| Working solution concentration | 78mg / mL | 10.4mg / mL |

Note: mouse dosage = Xmg / kg × 70kg × 0.0026 / 20g = 9.1X mg / kg.

**Table 4.** Putative Prototype & Metabolite Components related to YYGJ.

| No. | English Name | Formula | mzmed | rtmed | ms2Adduct | PPM |
|---|---|---|---|---|---|---|
| 1 | Ginsenoside f1 | C<sub>36</sub>H<sub>62</sub>O<sub>9</sub> | 621.4386 | 231.9 | [M-H2O+H]+ | 4.07 |
| 2 | (20r)-ginsenoside rh2 | C<sub>36</sub>H<sub>62</sub>O<sub>8</sub> | 667.4487 | 631.2 | [M+HCOO]- | 9.07 |
| 3 | Ginsenoside rd | C<sub>48</sub>H<sub>82</sub>O<sub>18</sub> | 945.5461 | 316.4 | [M-H]- | 3.48 |
| 4 | Ginsenoside ro | C<sub>48</sub>H<sub>76</sub>O<sub>19</sub> | 957.5052 | 344.5 | [M+H]+ | 0.14 |
| 5 | Succinic acid semialdehyde | C<sub>4</sub>H<sub>6</sub>O<sub>3</sub> | 101.0246 | 48 | [M-H]- | 1.82 |
| 6 | Succinic acid | C<sub>4</sub>H<sub>6</sub>O<sub>4</sub> | 117.0195 | 44.1 | [M-H]- | 1.44 |
| 7 | 5-aminopentanoic acid | C<sub>5</sub>H<sub>11</sub>NO<sub>2</sub> | 118.0864 | 53.2 | [M+H]+ | 1.26 |
| 8 | Trigonelline (n'-methylnicotinate) | C<sub>7</sub>H<sub>7</sub>NO<sub>2</sub> | 138.0553 | 51 | [M+H]+ | 2.52 |
| 9 | P-coumaraldehyde | C<sub>9</sub>H<sub>8</sub>O<sub>2</sub> | 147.0453 | 112 | [M-H]- | 1.02 |
| 10 | Trans-aconitic acid | C<sub>6</sub>H<sub>6</sub>O<sub>6</sub> | 173.0093 | 42.2 | [M-H]- | 0.80 |
| 11 | Garbanzol | C<sub>15</sub>H<sub>12</sub>O<sub>5</sub> | 271.0607 | 366.8 | [M-H]- | 0.02 |
| 12 | Costunolide | C<sub>15</sub>H<sub>20</sub>O<sub>2</sub> | 277.1451 | 372.9 | [M+HCOO]- | 2.07 |
| 13 | Gingerol | C<sub>17</sub>H<sub>26</sub>O<sub>4</sub> | 278.186 | 258.7 | [M-OH+H]+ | 5.88 |
| 14 | Ellagic acid | C<sub>14</sub>H<sub>6</sub>O<sub>8</sub> | 285.9885 | 47.3 | [M-NH3+H]+ | 5.26 |
| 15 | P-hydroxybenzoyl glucose | C<sub>13</sub>H<sub>16</sub>O<sub>8</sub> | 299.0798 | 369.7 | [M-H]- | 8.57 |
| 16 | (s)-scoulerine | C<sub>19</sub>H<sub>21</sub>NO<sub>4</sub> | 309.1129 | 72.7 | [M-NH3-H]- | 1.05 |
| 17 | Isorhamnetin | C<sub>16</sub>H<sub>12</sub>O<sub>7</sub> | 315.0510 | 406.7 | [M-H]- | 2.04 |
| 18 | Magnoflorine | C<sub>20</sub>H<sub>24</sub>NO<sub>4</sub>+ | 323.154 | 570.3 | [M-H2O-H]- | 5.7 |
| 19 | (-)-arctigenin | C<sub>21</sub>H<sub>24</sub>O<sub>6</sub> | 371.1493 | 364.6 | [M-H]- | 1.90 |
| 20 | Isopentenyl adenosine | C<sub>15</sub>H<sub>21</sub>N<sub>5</sub>O<sub>4</sub> | 380.1577 | 446.7 | [M+HCOO]- | 0.39 |
| 21 | 4'-demethylepipodophyllotoxin | C<sub>21</sub>H<sub>20</sub>O<sub>8</sub> | 384.1204 | 50.2 | [M-OH+H]+ | 0.13 |
| 22 | Gibberellin a44 diacid | C<sub>20</sub>H<sub>28</sub>O<sub>6</sub> | 425.1728 | 333.8 | [M+HCO3]- | 7.76 |
| 23 | Soyasapogenol E | C<sub>30</sub>H<sub>48</sub>O<sub>3</sub> | 440.338 | 454.7 | [M-NH3+H]+ | 6.93 |
| 24 | Evodiamine | C<sub>19</sub>H<sub>17</sub>N<sub>3</sub>O | 304.1444 | 4.8 | [M+H]+ | 0.13 |
| 25 | Isoquercitrin | C<sub>21</sub>H<sub>20</sub>O<sub>12</sub> | 463.091 | 278.2 | [M-H]- | 6.06 |
| 26 | Isorhamnetin-3-o-glucoside | C<sub>22</sub>H<sub>22</sub>O<sub>12</sub> | 477.1032 | 289.6 | [M-H]- | 1.35 |
| 27 | Naringin | C<sub>27</sub>H<sub>32</sub>O<sub>14</sub> | 579.1691 | 294.7 | [M-H]- | 4.87 |
| 28 | Magnoline | C<sub>36</sub>H<sub>40</sub>N<sub>2</sub>O<sub>6</sub> | 595.2869 | 433.3 | [M-H]- | 9.33 |
| 29 | Hesperetin 7-neohesperidoside | C<sub>28</sub>H<sub>34</sub>O<sub>15</sub> | 609.1794 | 297.8 | [M-H]- | 5.06 |
| 30 | Amorphigenin | C<sub>23</sub>H<sub>22</sub>O<sub>7</sub> | 821.2814 | 572.4 | [2M+H]+ | 1.24 |

Note: Drug-likeness was evaluated according to TCMSP-based DL index ≥0.18 and Swiss ADME-based predictions; mz: mass-to-charge ratio; formula: the chemical formula of the constituents; rtmed: retention time; ms2Adduct: the type of ionization adduct form of the constituents；PPM: the mass error between the detected mass and the theoretical mass (<10 ppm).

**Table 5.** Molecular docking between proteins and constituents related toYYGJ.

| Name<br>CAS | Magnoline<br>6869-66-1 | Magnoflorine<br>2141-09-5 | Evodiamine<br>518-18-3 | Naringenin<br>480-41-1 | Isorhamnetin<br>480-19-3 | (-)-arctigenin<br>7770-78-7 | Daurisoline<sup>*</sup><br>70553-76-3 |
|---|---|---|---|---|---|---|---|
| p38MAPK | -8.9 | -7.9 | -7.9 | -7.7 | -7.6 | N | -8.7 |
| PI3K | -10.5 | -8.4 | -9.2 | -8.4 | -8.2 | -8.4 | -10.7 |
| Smad2 | -8.7 | -7.5 | -7.5 | -7.3 | -7.2 | -7.1 | -9.1 |
| Bcl-2 | -8.1 | N | -8 | N | -7.5 | N | -8.7 |
| BAX | -7.9 | N | -7.1 | N | N | N | -7.3 |
| ABCG2 | -9.5 | -7.5 | -8.7 | -8.2 | -8.1 | -7.2 | -9.1 |
| SRGN | -9.3 | -7.3 | -7.6 | -7 | -7.4 | N | -8.5 |
| TGFβ2 | N | N | N | N | N | N | -7.1 |

<sup>\*</sup> Daurisoline as control for magnoline, but not detected in YYGJ. There were 30 kinds compounds related to YYGJ-containing serum compared with blank serum and YYGJ lyophilized powder.

**Table 6.** Comparison of MD between SRGN-magnoline and SRGN-daurisoline, evodiamine.

| **Index** | **362563** | **362563** | **442088** | **51106** |
|---|---|---|---|---|
| Ligand RMSD (nm) | 0.5-1.0 | 0.5-1.2 | 0.8–1.5 nm | 1.0–1.8 |
| Protein RMSD (nm) | 1.0-1.5 | 1.0-1.8 | 1.2-2.2 | 1.5-2.5 |
| Rg (nm) | 2.2-2.6 | 2.2-3.0 | 2.3-3.0 | 2.5-3.2 |
| Average number of hydrogen bonds | 3-4 | 2-3 | 1–3 | 1–3 |
| SASA (nm<sup>2</sup>) | 120-180 | 120-180 | 125-185 | 130-190 |
| Concentration of FEL low-energy region | High | High | Moderate | Low |
| Overall binding stability | Best | Optimal | Good | Fair |

Sulfation of SRGNGlu
bDGalNAc(1→4)bDGlcA(1→3)bDGal(1→3)bDGal(1→4)aDXylP(1→)PROA
Glycosylation of SRGN
aLIdoA(1→4)bDGlcNAc(1→4)bDGlcA(1→3)bDGlc(1→3)bDGal(1→4)aDXylP(1→)PROA-94

## Author Contributions

Conceptualization and Writing-original draft: Yongwei Li, Xiaoxiao Wang and Jinmei Luo. Funding acquisition and Methodology: Luojin Mei and Yongwei Li. Data curation, Formal analysis, and Investigation: Xiaoxiao Wang, Haixia Sun and Yongwei Li, Software and Visualization: Haixia Sun and Xiaoxiao Wang.

## Acknowledgements

We thank Jinmei Lin for technical support. The authors used Kimi (Moonshot AI) to improve the language including spelling and grammar mistakes. The authors reviewed and edited all AI-assisted output and take full responsibility for the manuscript.

## Ethics approval and consent to participate

Not Applicable for patient’s ethics approval.

## Funding statement

Supported by Guangdong Basic and Applied Basic Research Foundation, China, No. 2022A1515011689, 2023A1515011937

Construction project of inheritance studio of national famous and old traditional Chinese Medicine experts, No.140000020132 Integrated Chinese and Western Medicine "Flagship" Department Development Project, No. Guo Zhong Yi Yao Zong Jie He Han [2024] No. 221)

## Competing Interests

The authors declare no potential conflicts of interest.

---

Sulfation of SRGNGlu

bDGalNAc(1→4)bDGlcA(1→3)bDGal(1→3)bDGal(1→4)aDXylP(1→)PROA

Glycosylation of SRGN

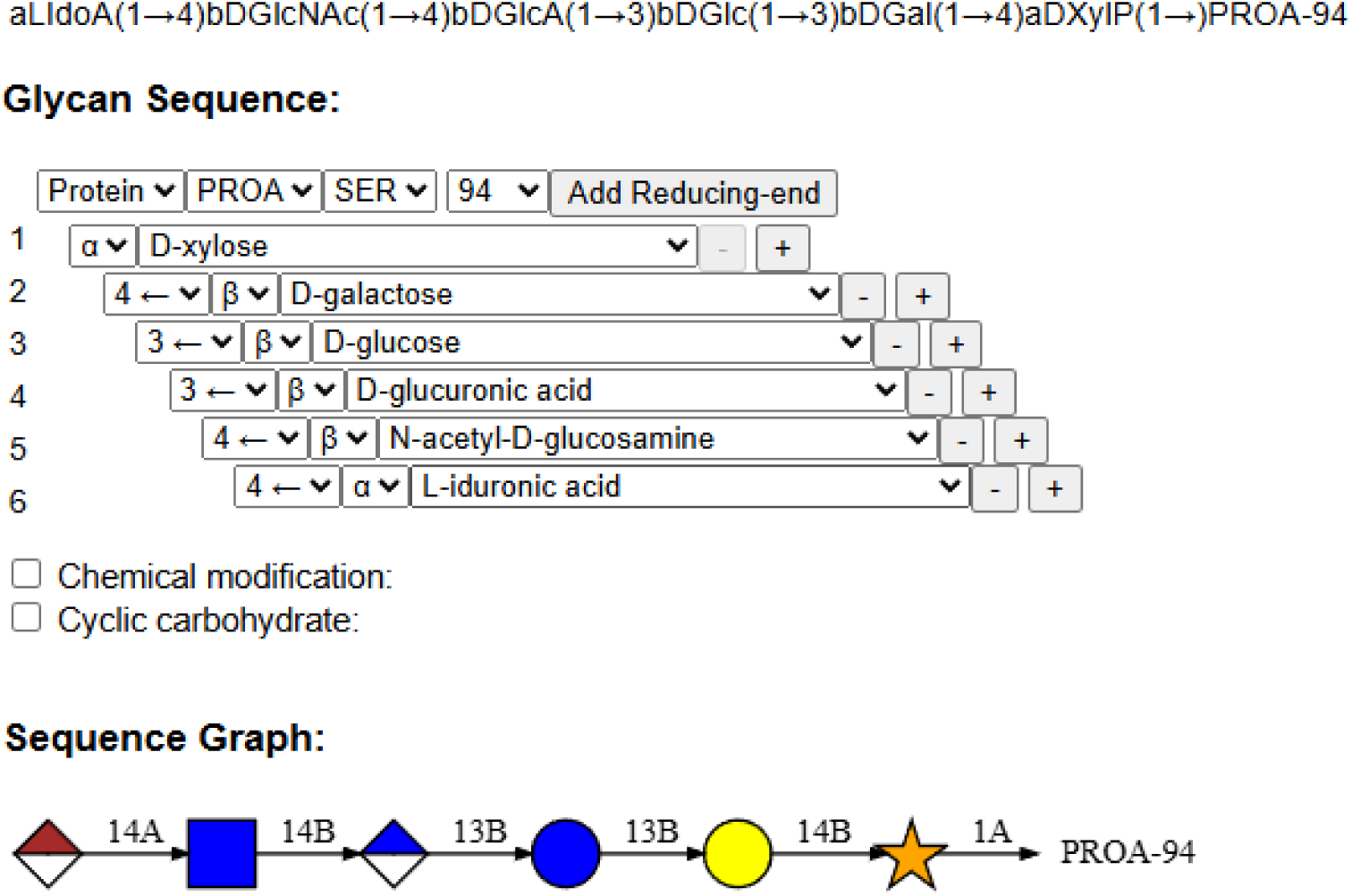

## Notes

### Competing Interest Statement

The authors have declared no competing interest.

