## SupplementaryMDformagnoline for "Serglycin’s role in Sorafenib Resistance and Is Counteracted by Yin Yang Gong Ji *via* the SRGN/TGFβ2 Axis in Primary Liver Cancer"

### Slide 1
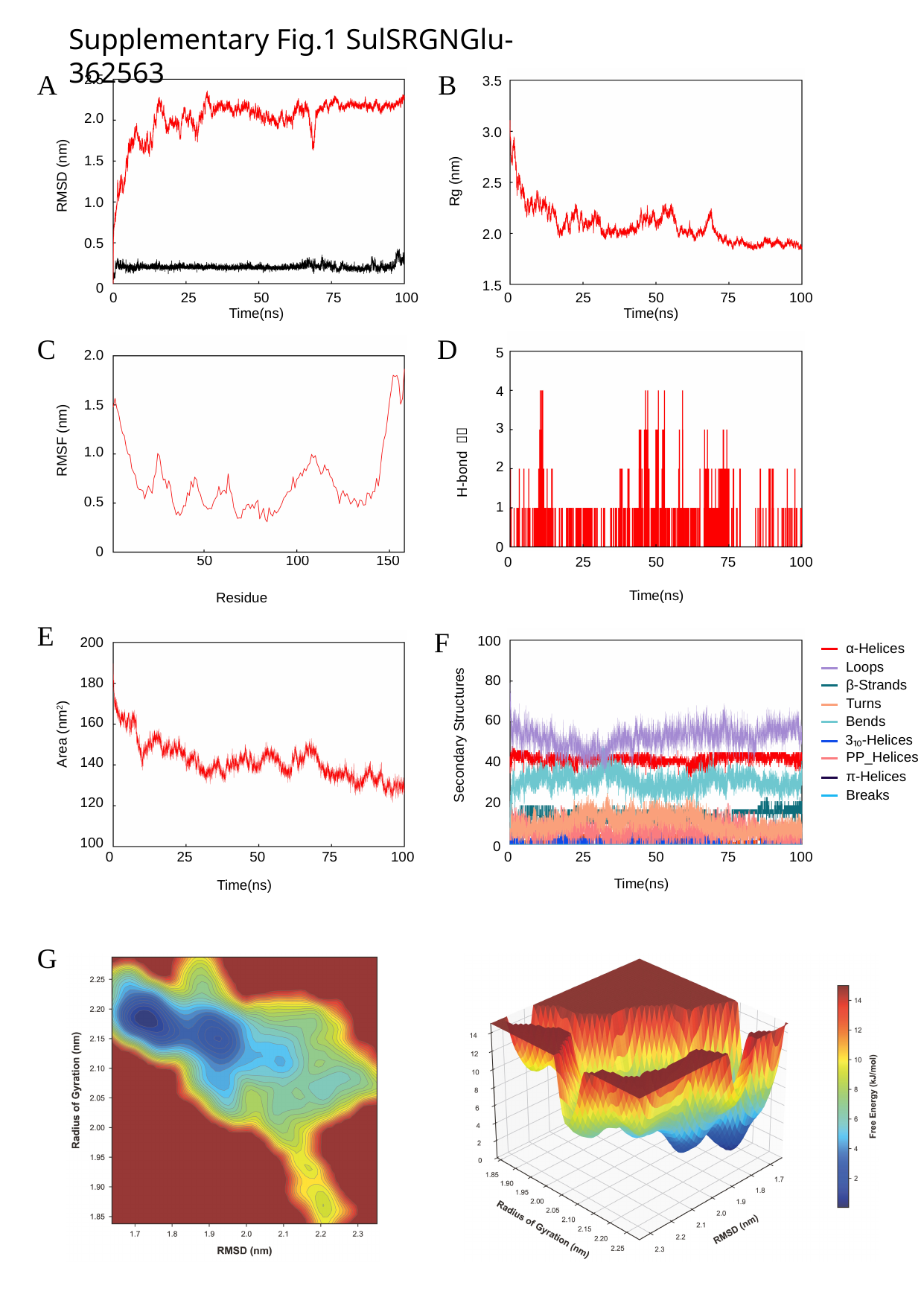

Supplementary Fig.1 SulSRGNGlu-362563
A
B
2.5
3.5
2.0
3.0
Ligand
RMSD (nm)
1.5
Protein
Rg (nm)
2.5
1.0
2.0
0.5
1.5
0
0
25
50
75
100
0
25
50
75
100
Time(ns)
Time(ns)
C
D
5
2.0
4
1.5
RMSF (nm)
3
H-bond 数量
1.0
2
0.5
1
0
0
50
100
150
0
25
50
75
100
Time(ns)
Residue
E
F
100
200
α-Helices
Loops
80
Secondary Structures
180
β-Strands
Turns
Area (nm^2^)
60
Bends
160
3⏨-Helices
PP_Helices
40
140
π-Helices
Breaks
120
20
100
0
0
25
50
75
100
0
25
50
75
100
Time(ns)
Time(ns)
G

### Slide 2
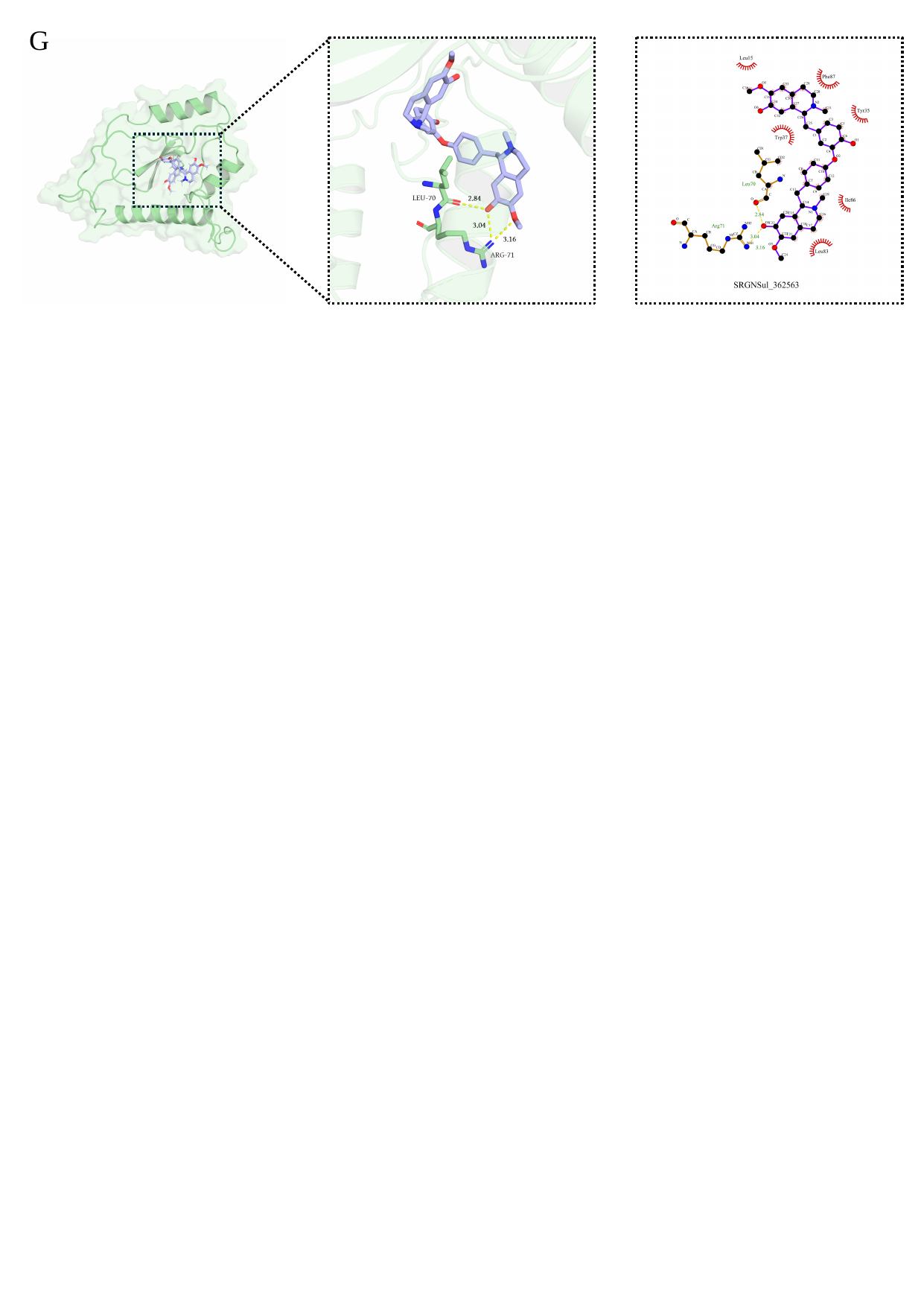

G

### Slide 3
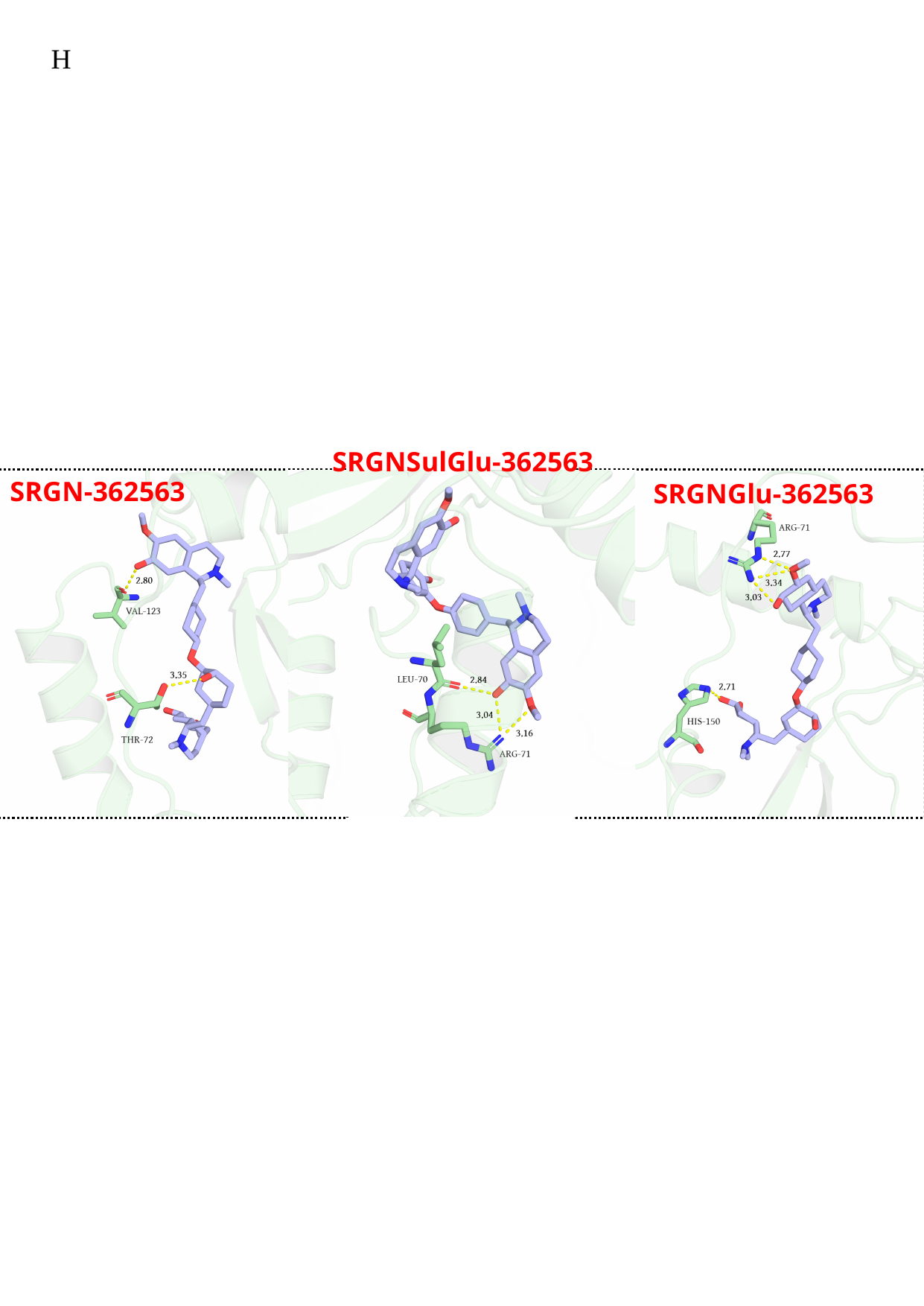

H
SRGNSulGlu-362563
SRGN-362563
SRGNGlu-362563
